# Genomic, structural, and evolutionary characterization of a novel victorivirus associated with *Colletotrichum graminicola*

**DOI:** 10.64898/2026.12.11.773283

**Authors:** Andrés G. Jacquat, Ana I. López-Sesé, Silvia Gutiérrez-Sánchez, Serenella A. Sukno, Humberto J. Debat, María D. García-Pedrajas

## Abstract

A survey of mycoviral infection in the maize anthracnose pathogen *Colletotrichum graminicola* identified a previously undescribed victorivirus in three isolates from Brazil, which we designated Colletotrichum graminicola victorivirus 1 (CgVv1). The three virus variants shared 96.3–97.0% genome-wide nucleotide identity, whereas the predicted RNA-dependent RNA polymerase (RdRp) showed at most 57.85% amino acid identity to reference sequences, supporting species-level distinctness. Maximum-likelihood phylogenetic analysis placed CgVv1 in the genus *Victorivirus* of the family *Pseudototiviridae*, although substitution saturation limited interpretation of deeper relationships. AlphaFold2 models predicted a coat protein (CP) fold structurally similar to that of *Leishmania* RNA virus 1 (TM-score = 0.85), supporting a candidate T=2 capsid architecture. The RdRp displayed the conserved polymerase fold and catalytic GDD motif. Analysis of the overlapping AUGA region associated with translational termination–reinitiation identified hairpins as minimum-free-energy structures, whereas pseudoknot-constrained folding showed no thermodynamic advantage under the models tested. Both coding regions showed low dN/dS ratios, consistent with purifying selection. Although CgVv1 codon usage correlated with that of its host, low tRNA adaptation and codon-pair bias, together with comparative analyses across fungal hosts, suggested that shared GC composition rather than host-specific translational adaptation may explain this similarity. To our knowledge, CgVv1 is the first mycovirus identified in *C. graminicola*; these findings expand the known diversity of victoriviruses associated with *Colletotrichum* and provide hypotheses for future functional studies.

## Introduction

*Colletotrichum graminicola* is a hemibiotrophic phytopathogenic fungus of considerable agronomic importance and the causal agent of maize anthracnose (**Khan & Hsiang, 2003; Sukno et al., 2008; Rogério et al., 2025**). Its infection cycle comprises an initial asymptomatic biotrophic phase, during which the fungus colonizes living host cells, followed by a necrotrophic phase characterized by tissue damage and necrosis associated with the production of enzymes and toxins (**Khan & Hsiang, 2003**). In addition to foliar infection, the fungus can infect roots and colonize stems and leaves systemically (**Sukno et al., 2008**). High genetic variability, potentially promoted by recombination and the long-distance dissemination of the pathogen through contaminated seeds, contributes to the emergence and spread of diverse fungal populations (**da Silva et al., 2020; Rogério et al., 2025**), complicating the development and maintenance of durable host resistance. Consequently, *C. graminicola* poses a significant threat to maize production, causing foliar blight, stalk rot, and seedling mortality.

Mycoviruses are viruses that infect and replicate within fungal cells and are widely distributed across major fungal groups. Their genomes consist predominantly of double-stranded RNA (dsRNA) or single-stranded RNA (ssRNA), although mycoviruses with DNA genomes have also been reported (**Ghabrial et al., 2015; Zhong et al., 2017; Zhang et al., 2022**). Although many mycovirus infections are latent or asymptomatic, these viruses can influence host physiology and phenotype, affecting mycelial growth, sporulation, pigmentation, secondary metabolism, and interactions between fungal pathogens and their plant hosts (**Urayama et al., 2010; García-Pedrajas et al., 2019; Wang et al., 2022**).

Among the phenotypic effects associated with mycovirus infections, hypovirulence is of particular interest. This phenomenon involves a reduction in fungal virulence or pathogenicity following viral infection, potentially decreasing disease severity in the plant host. The capacity of certain mycoviruses to attenuate fungal pathogenicity has stimulated interest in their potential application as biological control agents, a strategy commonly referred to as virocontrol (**Ghabrial & Suzuki, 2009; García-Pedrajas et al., 2019**). More broadly, by modulating fungal physiology, virulence, and ecological roles, mycoviruses may influence host–environment interactions, although the extent and mechanisms of these effects remain incompletely understood (**Jacquat et al., 2026a**). Mycovirus-associated effects are diverse and depend on the virus–host combination; infections may also be asymptomatic or associated with increased virulence. This scenario highlights the need to characterize their phenotypic consequences on a case-by-case basis (**Jacquat et al., 2026a**).

A growing diversity of mycoviruses are being reported in the phytopathogenic genus *Colletotrichum*. Early studies detected virus-associated dsRNA elements in isolates belonging to the *C. gloeosporioides* complex (**Dale et al., 1988**), followed by the molecular characterization of a gammapartitivirus in *C. acutatum* (**Zhong et al., 2014**), a trisegmented dsRNA mycovirus in *C. gloeosporioides* (**Zhong et al., 2016**), and an ourmia-like virus in the same species (**Guo et al., 2019**). Subsequent studies have identified additional mycoviruses in *Colletotrichum* species including *C. fructicola*, *C. higginsianum*, *C. alienum*, and *C. karstii*, with reported effects ranging from hypovirulence to mild hypervirulence, depending on the virus–host combination (**Olivé & Campo, 2021; Guo et al., 2022; Zhu et al., 2024; Zhang et al., 2025**). More recent reports have further expanded the known diversity of mycoviruses associated with *C. gloeosporioides* and *C. falcatum* (**Luo et al., 2025; Das & Bhat, 2026a, 2026b; Henrique et al., 2026**). The two recently characterized victoriviruses from *C. gloeosporioides* and *C. falcatum* possess dsRNA genomes containing two overlapping open reading frames (ORF) encoding the coat protein (CP) and RNA-dependent RNA polymerase (RdRp), respectively, with the overlap occurring at an AUGA motif associated with translational termination–reinitiation (**Das & Bhat, 2026a; Henrique et al., 2026**). Despite the increasing number of mycoviruses identified in *Colletotrichum* species, a search of the available scientific literature did not identify any published report describing mycoviruses in the causal agent of maize anthracnose *C. graminicola*.

Here, we report the identification and characterization of a previously undescribed victorivirus detected in three isolates of *C. graminicola*, which we designated Colletotrichum graminicola victorivirus 1 (CgVv1). We characterize its genome organization, phylogenetic position, and taxonomic distinctness relative to previously described victoriviruses. We further investigate its structural features through AlphaFold2-based modeling of the CP and RdRp, including the evaluation of a candidate T=2 capsid architecture. Comparative analyses of the three viral variants assess sequence conservation and selective constraints, while thermodynamic analyses against dinucleotide-shuffled controls examine predicted RNA structures upstream of the AUGA motif associated with translational termination–reinitiation. Finally, we compare genome composition and codon usage across related victoriviruses and fungal hosts to evaluate whether CgVv1’s GC-rich genomic profile is better explained by lineage-associated compositional constraints than by host-specific translational adaptation. To our knowledge, this study provides the first report of a mycovirus associated with *C. graminicola* and establishes a comparative genomic and in silico structural framework for further investigations of victorivirus evolution and genome expression.

## Materials and Methods

### Fungal isolates, RNA extractions, and high-throughput sequencing

A collection of 21 *C. graminicola* isolates sampled in Brazil (Table 1) was screened for the presence of mycoviral double-stranded RNAs (dsRNAs), the replicative intermediate of all RNA viruses. To obtain samples enriched in dsRNAs, fungal tissue from each individual isolate was harvested from the surface of a PDA plate, disrupted with glass beads, and subjected to chromatography on cellulose using a modified minipreparation protocol (**Jacquat et al., 2026b**). Samples were treated with DNase I (Invitrogen) to eliminate traces of genomic DNA that could interfere with the detection of high molecular weight mycovirus dsRNA segments, and then analyzed by electrophoresis on a 0.8% agarose gel stained with ethidium bromide. Total RNA was extracted from mycelium of the *C. graminicola* isolates exhibiting dsRNA segments, ground in liquid nitrogen, using the Spectrum Plant Total RNA kit (Sigma-Aldrich). For viral genome identification, ribosomal RNA-depleted, strand-specific (directional) long non-coding RNA libraries were prepared using random hexamer priming (Novogene Europe, Cambridge, UK) and sequenced on an Illumina NovaSeq X Plus platform (2 x 150 bp paired-end reads).

**Table 1.** *Colletotrichum graminicola* isolates from Brazil analyzed for the presence of mycoviral double-stranded RNAs.

| **Isolate** | **Year of sampling** | **State** | **Source** |
|---|---|---|---|
| BR-19920-1 | 2016 | Salto Grande, São Paulo | Rogério et al., 2023 |
| BR-73000-1* | 2015 | Sobradinho, Paraná | Rogério et al., 2023 |
| BR-73800-1 | 2015 | Formosa, Goiás | Rogério et al., 2023 |
| BR-73850-1 | 2015 | Cristalina, Goiás | Rogério et al., 2023 |
| BR-75800-1 | 2016 | Jataí, Goiás | Rogério et al., 2023 |
| BR-75900-1* | 2015 | Rio Verde, Goiás | Rogério et al., 2023 |
| BR-75960-1 | 2015 | Goiás | Rogério et al., 2025 |
| BR-76170-2 | 2015 | Anicuns, Goiás | Rogério et al., 2023 |
| BR-76170-3 | 2015 | Anicuns, Goiás | Rogério et al., 2023 |
| BR-79550-1 | 2016 | Acreúna, Goiás | Rogério et al., 2023 |
| BR-85807-1 | 2016 | Cascavel, Paraná | Rogério et al., 2023 |
| BR-85925-1 | 2015 | Novo Sobradinho, Paraná | Becerra et al., 2026 |
| BR-85925-2 | 2015 | Novo Sobradinho, Paraná | Rogério et al., 2023 |
| BR-85955-2 | 2016 | Maripá, Paraná | This study |
| BR-87120-1 | 2016 | Floresta, Paraná | Rogério et al., 2023 |
| BR-98250-1 | 2015 | Saldanha Marinho, Rio Grande do Sul | Rogério et al., 2023 |
| BR-98290-1 | 2015 | Condor, Rio Grande do Sul | Rogério et al., 2023 |
| BR-40000-1 | 2016 | Bahia | Rogério et al., 2023 |
| CG-1P_1M | 2007 | Ipameri, Goiás | Rogério et al., 2023 |
| JAB2* | N/D | N/D | Rech et al., 2014 |
| M5.001 | 1990 | N/D | Vaillancourt & Hanau, 1992 |

\*: Isolates in which double-stranded RNAs indicative of mycovirus infection were detected. N/D, no data available.

### De novo assembly and genome annotation

Raw paired-end reads were quality-filtered and adapter-trimmed using fastp (version 0.23.4; **Chen et al., 2018**) with standard parameters. Cleaned reads were assembled de novo in parallel using rnaviralSPAdes (version 3.15.5; **Bushmanova et al., 2019**) and Trinity (version 2.15.1; **Grabherr et al., 2011**) to cross-validate viral contigs. Contigs longer than 300 nt were screened for viral signatures using DIAMOND BLASTx (version 2.2.5; **Buchfink et al., 2021**) with an E-value threshold < 1e-5 against a curated mycovirus protein database. Candidate contigs were manually curated using Geneious Prime (version 2023.2.1; **Kearse et al., 2012**) and NCBI ORFfinder. Sequencing depth, coverage, ORF architecture, and coding-strand orientation were systematically evaluated. Strand-specific reads were mapped back to assembled contigs using Bowtie 2 (version 2.5.5; **Langmead & Salzberg, 2012**) to verify genomic termini and differentiate coding from template strands. Conserved protein domains were identified using NCBI CD-Search against the Conserved Domain Database (CDD; Wang et al., 2023) with default parameters.

### Sequence alignment and palmprint identification

Pairwise amino acid identities of predicted RdRp sequences were calculated across aligned, ungapped positions using BLASTp (**Altschul et al., 1997**) on the NCBI web server. Gap-free, collinear genome alignments of the three virus isolates were used to estimate per-site polymorphism and sliding-window nucleotide diversity (150-nt window, 10-nt step). For phylogenetic analyses, multiple sequence alignments of RdRp amino acid sequences were constructed using MAFFT with the FFT-NS-i iterative refinement strategy, incorporating structural information via the Database of Aligned Structural Homologs (DASH) framework (**Katoh et al., 2019**). Catalytic palmprint motifs (A, B, and C) of the RdRps were identified using PalmScan v2.0 (Serratus/PalmDB framework; **Edgar et al., 2022**) with default PSSM search parameters (-search_pssms). Extracted palmprint sequences were aligned using MAFFT-DASH, visualized in Unipro UGENE (**Okonechnikov et al., 2012**).

### Genetic diversity, recombination, and molecular evolution

Single-nucleotide polymorphisms (SNPs) across full-length aligned genomes were classified as synonymous or nonsynonymous within their respective open reading frames, and transition/transversion (Ts/Tv) ratios were calculated. Selective pressure was evaluated by estimating nonsynonymous (dN) and synonymous (dS) substitution rates using the Nei-Gojobori (NG86; **Nei and Gojobori, 1986**) and Li-Wu-Luo (LWL85; **Li et al., 1985**) methods to determine substitution ratios (omega = dN/dS). Nonsynonymous substitutions were scored for physicochemical severity using Grantham’s distance matrix (**Grantham, 1974**) and mapped onto genomic coordinates.

To estimate sequence variation and evaluate evolutionary constraints across protein-coding regions, genome-wide nucleotide diversity (pi) was calculated across collinear, gap-free full-length genome alignments using a sliding-window approach (150-nt window, 10-nt step). Non-synonymous SNPs were mapped to their exact genomic nucleotide coordinates, and the physicochemical severity of deduced amino acid replacements was quantified using Grantham’s distance matrix (**Grantham, 1974**) and categorized into conservative (<= 50), moderately conservative (51-100), moderately radical (101-150), or radical (> 150) changes.

### Phylogenetic analysis and substitution saturation

Maximum-likelihood (ML) phylogenetic inference was performed using IQ-TREE (version 2.2.0) with best-fit substitution models selected by ModelFinder (**Kalyaanamoorthy et al., 2017**) and 1,000 ultrafast bootstrap replicates (**Hoang et al., 2018**). *Victorivirus* monophyly and genus integrity were evaluated using a rooting-independent bipartition approach. Substitution saturation was evaluated in R (version 4.3.1; **R Core Team, 2023**) using the ape and phangorn packages by regressing observed pairwise amino acid p-distances against ML patristic distances extracted from the IQ-TREE output file.

### Protein structure prediction, confidence, and structural comparisons

Three-dimensional structural models of the coat protein (CP; monomers and homodimers) and RdRp for all three isolates were predicted using AlphaFold2 (**Jumper et al., 2021**). Model confidence was evaluated using the per-residue predicted Local Distance Difference Test (pLDDT) averaged over structural domains. Intrinsic protein disorder was predicted using metapredict (version 2.0) and cross-validated against pLDDT profiles. Inter-isolate structural conservation was quantified by root-mean-square deviation (RMSD) of C-alpha atoms following superposition. Structural homologs were identified using Foldseek (van **Kempen et al., 2024**) against the Protein Data Bank (PDB) and AlphaFold Database (AFDB50, Swiss-Prot, and reference proteomes), ranked by E-value and TM-score. Pairwise structural superpositions and rendering were performed using TM-align and PyMOL (version 2.5). Cross-species per-residue conservation was mapped onto 3D structures using alignments of representative totivirids.

### RNA secondary-structure and thermodynamic analyses of UTRs

Minimum free energy (MFE) secondary structures and base-pairing ensembles of the 5’ and 3’ untranslated regions (UTRs) were predicted using the RNAfold module of the ViennaRNA package v2.5.1 (**Lorenz et al., 2011**) operating under standard default thermodynamic parameters at 37 °C. To evaluate potential non-nested tertiary cross-links within terminal genomic regions, candidate pseudoknot interactions were assessed using the ProbKnot algorithm (**Bellaousov & Mathews, 2010**).

### RNA secondary-structure and thermodynamic analyses of AUGA flanking regions

The overlapping ORF1/ORF2 junctions across 18 clade b victoriviruses (**Fig. 2**) were screened for stop–restart motifs using NCBI ORFfinder. Among these, 15 sequences harbored a 5′-AUGA-3′ tetranucleotide motif, two contained a 5′-UAAUG-3′ pentanucleotide motif, and one lacked an overlapping sequence motif. The 17 sequences containing overlapping motifs were retained for structural analysis. Genomic windows of 100 nucleotides (nt) were systematically extracted upstream (−100 to −1 nt relative to the first base of the motif) and downstream (+4 to +103 nt for 4-nt motifs, or +5 to +104 nt for 5-nt motifs) to capture the regions immediately flanking the stop–restart site. Upstream and downstream sequences were evaluated both independently and in combination to detect non-nested tertiary RNA structures, such as pseudoknots, potentially involved in translational reinitiation.

Secondary structure predictions and energy evaluations were conducted using the RNAstructure software suite v6.4 (**Reuter & Mathews, 2010**) operating under standard default parameters at 37 °C. First, base-pairing probability ensembles were generated by calculating the Boltzmann partition function using the partition module (**Mathews et al., 1999**). To evaluate potential non-nested tertiary cross-links, maximum expected accuracy structures were predicted via the ProbKnot algorithm (**Bellaousov & Mathews, 2010**). As a topological baseline, canonical knot-free MFE secondary structures were predicted using the standard Fold algorithm (**Mathews et al., 1999**). To ensure strict thermodynamic comparability between knot-free and pseudoknot-containing conformations, folding Gibbs free energies (ΔG) for all predicted structures were recalculated using Energy Function 2 (efn2) under the nearest-neighbor thermodynamic parameter model. The net thermodynamic favorability of pseudoknot formation was defined as ΔΔG = ΔG ProbKnot – ΔG MFE.

The thermodynamic Z-score was calculated using the formula Z = (MFE native – MFE shuffled mean) / MFE shuffled standard deviation. For each native 100-nt sequence, a null distribution of 100 randomized control sequences was generated using a custom Python implementation of the Altschul-Erickson graph-theoretic spanning tree algorithm (**Altschul & Erickson, 1985**). This shuffling method maintains exact native single-nucleotide and dinucleotide frequencies, thereby controlling for GC content and base-stacking biases. The MFE of each shuffled sequence was calculated using Fold and recalculated via efn2. Structures exhibiting Z ≤ -2.0 (corresponding to p < 0.05) were classified as statistically stabilized by evolutionary selective pressure. Compartmentalized arc diagrams illustrating region-specific base-pairing patterns were rendered using custom Python scripts built upon Matplotlib v3.7.

### Codon usage and genome composition

Codon usage bias was evaluated for concatenated CP and RdRp coding sequences. Overall GC content, positional GC content at each codon position (GC1, GC2, GC3), relative synonymous codon usage (RSCU), and the effective number of codons (ENC; **Wright, 1990**) were calculated. The relative contributions of mutational pressure and natural selection were evaluated using ENC plots (ENC vs. GC3) and neutrality plots (GC12 vs. GC3; **Sueoka, 1988**) following the analytical framework previously applied to fungal RNA virus genomes (**Jacquat et al., 2024**). Dinucleotide bias was expressed as observed-to-expected odds ratios (**Burge et al., 1992**). Principal component analysis (PCA) of per-virus RSCU values across Pseudototiviridae RdRp genes was performed to identify the principal axes of codon-usage variation and their correlation with GC3.

Host codon usage parameters were calculated from all clean coding sequences of *C. graminicola* (RefSeq assembly accession: GCF_000149035.1), serving as a high-quality reference genome for the genus Colletotrichum. The codon adaptation index (CAI; **Sharp & Li, 1987**), tRNA adaptation index (tAI), and codon-pair bias (CPB; **Coleman et al., 2008**) were evaluated against host gene distributions. Host tRNA genes (n = 311) were annotated using tRNAscan-SE v2.0 (**Lowe & Chan, 2016**), and tAI values were calculated using selective constraints and wobble-pairing efficiency weights (**dos Reis et al., 2004**).

To test whether viral nucleotide composition reflects host adaptation, the GARP index (combined amino acid frequency of Gly, Ala, Arg, and Pro) was compared across a panel of victoriviruses and their respective fungal hosts, encompassing high-GC hosts (*Colletotrichum gloeosporioides, Magnaporthe oryzae, Sclerotinia sclerotiorum, Aspergillus spp.*) and low-GC hosts (Saccharomyces cerevisiae viruses ScV-L-A and ScV-L-BC). Within-genus linear regression was used to correlate viral and host GARP indices. Amino acid composition of viral proteins was further compared against the predicted proteomes of *C. graminicola* and other fungal species exhibiting diverse genomic GC contents (*Neurospora crassa, Aspergillus fumigatus, Fusarium graminearum, Zymoseptoria tritici, and Saccharomyces cerevisiae*).

### Data availability

Complete genome sequences of the three isolates are deposited in GenBank and are provided as Supplementary Material 1.

## Results

### Identification of a novel mycovirus in Colletotrichum graminicola and analysis of its genomic organization

With the aim of identifying mycoviruses in *C. graminicola*, we searched for the presence of mycoviral dsRNAs in a collection of 21 isolates collected in different areas of Brazil (**Table 1**). Three of them, isolates BR-75900-1, BR-73000-1 and JAB2, exhibited a single dsRNA segment of the same size, approximately 5–6 kb (**Fig. 1A**). The observation of the same dsRNA pattern in the three infected isolates suggested that they might harbor variants of the same mycovirus, which we designated Colletotrichum graminicola victorivirus 1 (CgVv1) based on the molecular and phylogenetic analyses detailed below and in the following section. The three viral variants were designated CgVv1-BR-73000-1, CgVv1-BR-75900-1 and CgVv1-JAB2, according to the fungal isolate they infect.

Directional RNA sequencing resolved, in every isolate, a monopartite, dicistronic genome of 5,109 nt with a GC content of ∼61% (**Table 2**), with a sequencing depth of 1,190x, 272x and 426x, respectively. The genome consists of a 211-nt 5′ UTR, followed by two overlapping open reading frames and a 72-nt 3′ UTR (**Fig. 1B**). ORF1 (nt 212–2557) encodes a 781-amino acid (aa) coat protein (CP) containing a conserved *Totivirus* coat protein domain (Pfam: pfam05518; aa 17–711). ORF2 (nt 2554–5037) encodes an 827-aa RNA-dependent RNA polymerase (RdRp) harboring a viral RdRp conserved domain (Pfam: pfam02123), which includes the catalytic palmprint region encompassing motifs A, B and C (**Fig. 1C**). The two cistrons overlap by four nucleotides at the conserved tetranucleotide AUGA (nt 2554–2557), in which the ORF1 stop codon (UGA) overlaps the ORF2 start codon (AUG) (**Fig. 1B**), the hallmark of the coupled termination–reinitiation (stop–restart) strategy used by victoriviruses (**Li et al., 2011**). The CP carries a C-terminal, proline/glycine-rich region (aa 641–781; **Fig. 1B**), a characteristic victorivirus feature (**Dunn et al., 2013**). The 5′ and 3′ UTRs fold into stable secondary structures, with ΔG values of approximately −89 to −90 kcal/mol for the 5′ UTR and approximately −24 to −26 kcal/mol for the 3′ UTR (**Fig. 1D**).

**Figure 1.**
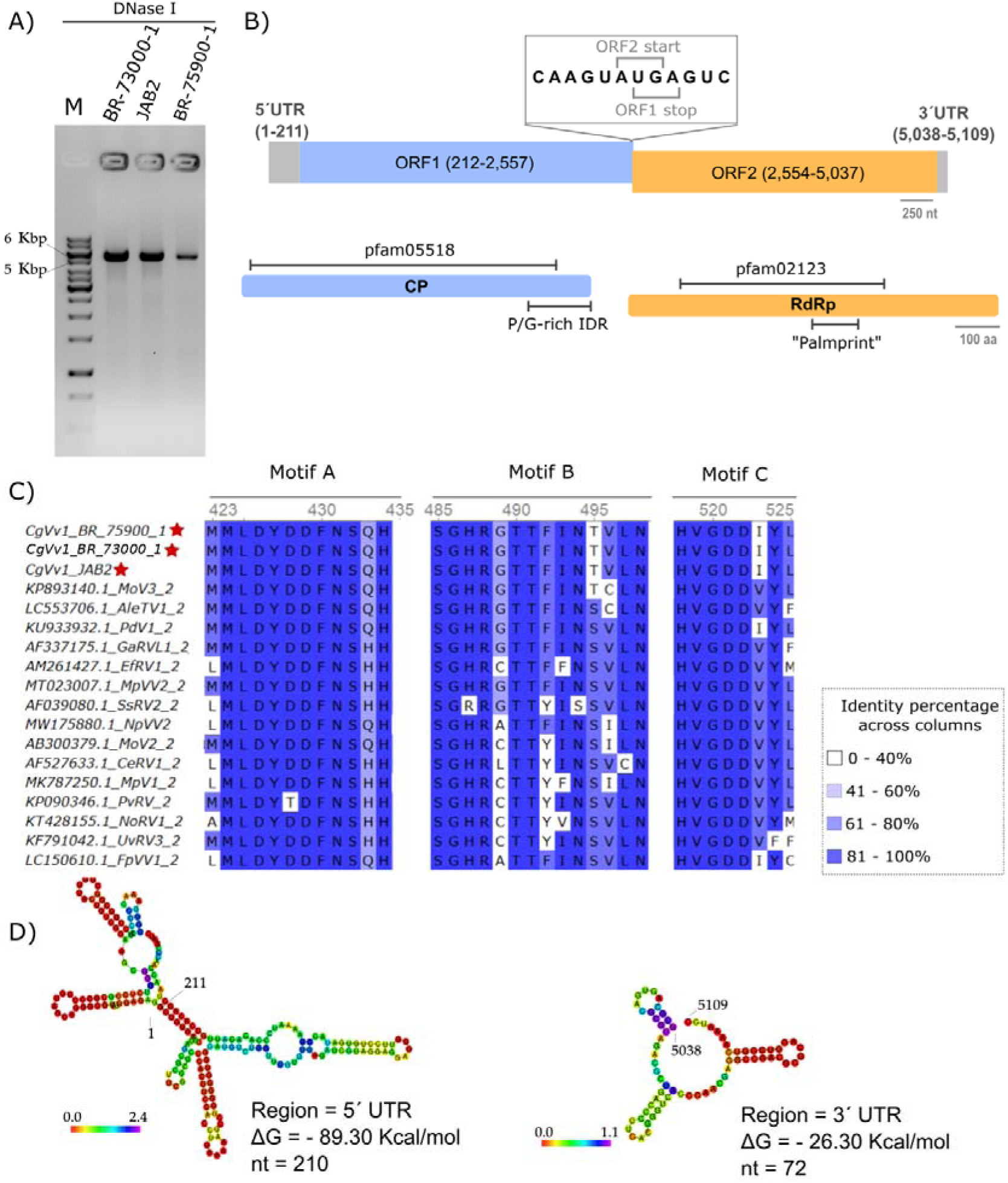
Molecular detection and genomic architecture of CgVv1. (A) Agarose gel profile of dsRNAs purified from *Colletotrichum graminicola* isolates BR-73000-1, JAB2 and BR-75900-1 following digestion with DNase I. Lane M, 1-kb DNA ladder (Thermo Fisher Scientific). (B) Full-length genomic organization (top) and protein domain architecture (bottom) of representative virus isolate CgVv1-BR-75900-1. Untranslated regions (UTRs) are indicated by gray boxes. ORF1 (coat protein, CP; blue box) and ORF2 (RNA-dependent RNA polymerase, RdRp; orange box) overlap via the conserved AUGA motif. Annotated domains include the coat protein domain (pfam05518), a C-terminal proline/glycine-rich intrinsically disordered region (P/G-rich IDR), and the viral RdRp domain (pfam02123) containing the catalytic palmprint region. Scale bars represent 250 nt (genome) and 100 aa (proteins). (C) MAFFT-DASH multiple sequence alignment of catalytic palmprint motifs (A, B, and C; **Edgar et al., 2022**) across clade b victoriviruses. CgVv1 variants are indicated by red stars. Numbers above the alignment denote positional coordinates. Per-column identity percentages were calculated using Unipro UGENE. (D) Minimum free energy secondary structures of the 5’ UTR and 3’ UTR of isolate CgVv1-BR-75900-1, colored by positional entropy

**Table 2.** Genome features of CgVv1 and its closest relatives.

| Feature | Value |
|---|---|
| Isolates | BR-75900-1 (reference), BR-73000-1, JAB2 |
| Genome type | Monopartite, dicistronic dsRNA |
| Genome length | 5,109 bp |
| GC content | 61.0–61.2 % |
| 5'UTR (length) | 211 nt (pos. 1–211) |
| ORF1 (Coat Protein, CP) | 2,346 nt / 781 aa (pos. 212–2557) [Pfam: pfam05518]<sup>a</sup> |
| ORF2 (RdRp) | 2,484 nt / 827 aa (pos. 2554–5037) [Pfam: pfam02123]<sup>b</sup> |
| ORF1/ORF2 overlap motif | 4 nt (AUGA, pos. 2554–2557)<sup>c</sup> |
| 3'UTR | 72 nt (pos. 5038–5109) |
| Closest BLASTp matches (RdRp)<sup>d</sup> | Gremmeniella abietina RNA virus L [NP_624332.2] (Identity: 57.85%; Query cover: 99%; E-value: 0.0) |
|  | Aspergillus lentulus totivirus 1 [YP_013024358.1] (Identity: 57.80%; Query cover: 100%; E-value: 0.0) |
|  | Erysiphe necator associated totivirus 1 [QLC27590.1] (Identity: 57.56%; Query cover: 100%; E-value: 0.0) |

**<sup>a</sup>** Pfam domain PF05518: Conserved Protein Domain Family of Totivirus coat protein (CP).
**<sup>b</sup>** Pfam domain PF02123: Conserved Protein Domain Family of Viral RNA-dependent RNA polymerase (RdRp\_4).
**<sup>c</sup>** Tetranucleotide sequence AUGA where UGA acts as the termination codon for ORF1 and AUG functions as the initiation codon for ORF2 (stop/restart translation mechanism).
**<sup>d</sup>** BLASTp searches were performed against the NCBI Non-Redundant (nr) Protein Database using the predicted RdRp amino acid sequence of the reference isolate BR-75900-1. Percent values indicate amino acid identity. Only the top three matches, ranked by percent identity, are shown in the table.

### CgVv1 represents a novel species within the genus Victorivirus

Maximum-likelihood analysis of RdRp amino-acid sequences across all ICTV-recognized *Alphatotivirineae* (**Table S1**) placed the three CgVv1 variants firmly within the genus *Victorivirus* (**Fig. 2**). According to our reconstruction, *Victorivirus* was not monophyletic and resolved into two strongly supported subclades (a and b; UF bootstrap 100% each). Moreover, the genera *Leishmaniavirus*, *Eimeriavirus*, and *Victorivirus* clustered into a unique clade, providing evidence of a probable recent common ancestor among them. This clade, designated Clade III, achieved maximum statistical support and corresponds to the ICTV-recognized family *Pseudototiviridae*. Additionally, two other clades grouping monogeneric families were resolved (Clades I and II): Clade II (*Totivirus* and *Quadrivirus*) received strong support (UFBoot2 = 98%), whereas Clade I (*Botybirnavirus*, *Phlegivirus*, *Megabirnavirus*, *Spicivirus*, and *Fusagravirus*) received moderate support (UFBoot2 = 87%). Clades I and II were recovered as sister groups sharing a common ancestor with maximum statistical support (UFBoot2 = 100%).A rooting-independent bipartition test found no edge separating all *Victorivirus* members from the remaining taxa, indicating that this non-monophyly is not an artifact of rooting.

According to the species demarcation criteria established by the ICTV for the order *Ghabrivirales*, viral genomes sharing <70% RdRp amino acid sequence identity are considered to represent distinct virus species, whereas those sharing ≥70% identity may be classified within the same species regardless of their host origin. Pairwise BLASTp comparisons of the predicted RdRp sequence of the variant CgVv1-BR-75900-1 against the non-redundant protein database of the NCBI showed a maximum amino acid identity of 57.85% with *Gremmeniella abietina* RNA virus L, followed by *Aspergillus lentulus* totivirus 1 (species *Victorivirus nijyuhachi*, genus *Victorivirus*; 57.80%) (**Table 2**).

Furthermore, the conserved RdRp palmprint domain (aa 411–513 in the deduced RdRp), which encompasses catalytic motifs A, B, and C (**Fig. 1C**), was extracted and benchmarked against the Serratus/PalmDB reference framework (**Edgar et al., 2022**). The comparison revealed a maximum of 63.4% amino acid identity to any database reference entry. These identity values fall well below the species demarcation thresholds established by both the ICTV (70%) and PalmDB (90%; **Babaian & Edgar, 2022**). We therefore conclude that CgVv1 is a novel species within the order *Ghabrivirales*, and that the three variants described here belong to this new species.

### Phylogenetic placement and broad evolutionary context of CgVv1

Because deep relationships among viral RdRps are prone to reconstruction errors, we systematically evaluated substitution saturation across the identified suprageneric clades (**Fig. S1**). Observed pairwise amino acid divergence (p-distance) plateaued at ∼0.85 with increasing evolutionary distance. Inter-clade comparisons (N = 5,483) exhibited severe saturation, displaying a mean patristic distance of 7.714 ± 0.475 (median = 7.720) and a mean p-distance of 0.823 ± 0.020 (median = 0.824), with 99.95% of pairs exceeding the 90% saturation mark (p >= 0.765). Similarly, intra-Clade I comparisons (N = 1,275) showed extensive saturation (mean p-distance = 0.793 ± 0.079, median = 0.828; mean patristic distance = 5.960 ± 1.813, median = 6.843), with 74.67% of pairs saturated. intra-Clade II (N = 595) displayed lower saturation levels (mean p-distance = 0.686 ± 0.076, median = 0.703; 9.75% saturated). Critically, however, intra-Clade III comparisons (N = 903), which encompass all *Victorivirus*, *Leishmaniavirus*, and *Eimeriavirus* isolates, remained entirely within the unsaturated, phylogenetically informative regime (mean patristic distance = 3.326 ± 1.036, median = 3.722, well below the 4.48 reliability threshold; mean p-distance = 0.631 ± 0.090, median = 0.668). Remarkably, 0.00% of intra-Clade III pairwise comparisons reached the saturation mark. The absence of detected substitution saturation indicates that the phylogenetic signal within Clade III is robust, supporting the proposed subdivision of the genus *Victorivirus* and placing the CgVv1 variants within clade b under reliable evolutionary parameters.

**Figure 2.**
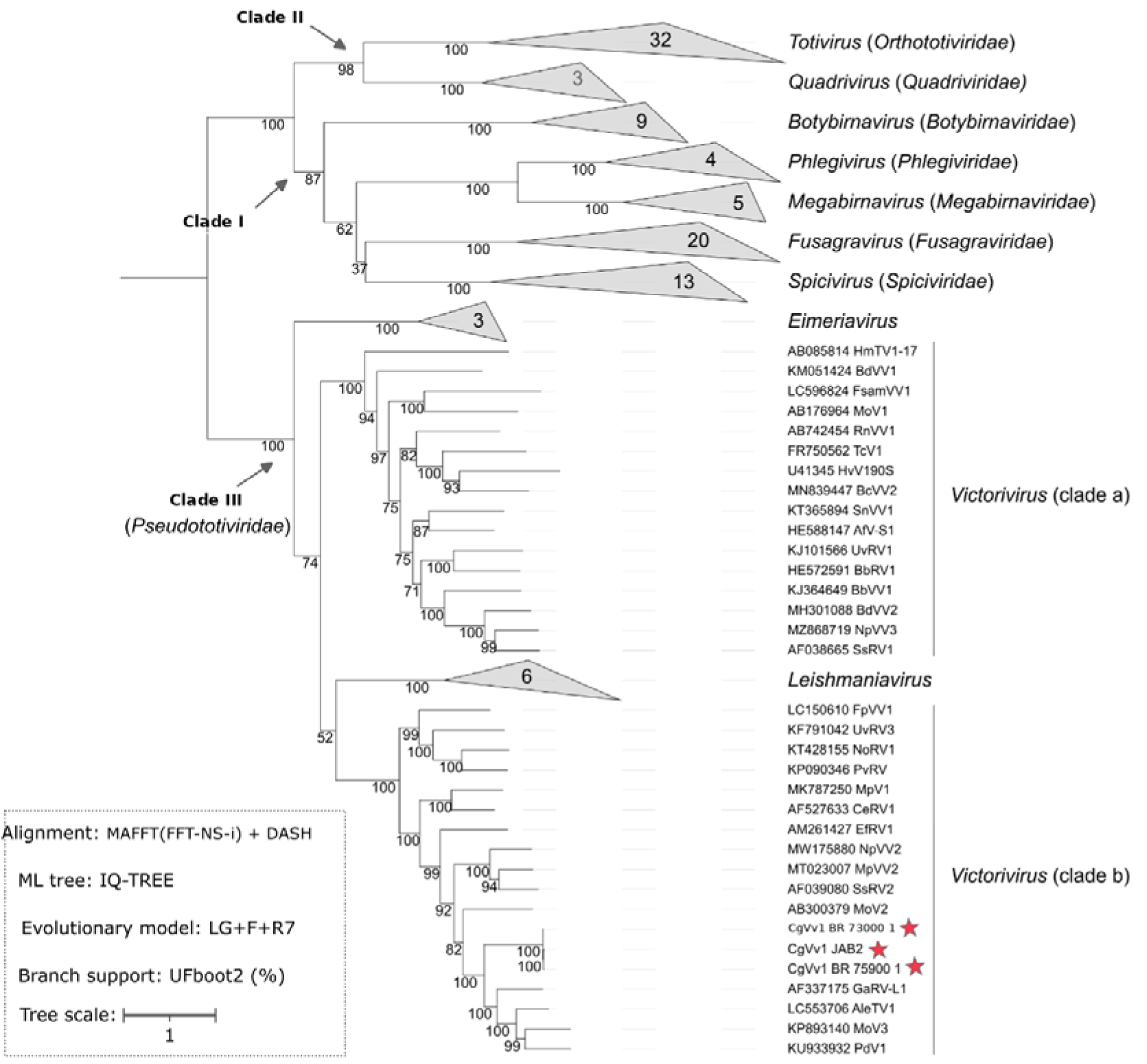
Phylogenetic placement of CgVv1 within the suborder *Alphatotivirineae*. Midpoint-rooted maximum-likelihood (ML) phylogeny derived from 130 RdRp amino acid sequences aligned with MAFFT-DASH. Tree reconstruction was executed in IQ-TREE using a ModelFinder-selected evolutionary model based on the Bayesian Information Criterion (LG+F+R7). Statistical branch support was estimated with 1,000 ultrafast bootstrap replicates (node support is displayed as %). Grey triangles represent collapsed clades, with the number of sequences in each clade indicated within the corresponding triangle. Red stars identify the three CgVv1 sequences included in the analysis. Clades I, II and III are indicated; Clade III corresponds to the family (*Pseudototiviridae*). Terminal labels indicate the NCBI accession numbers followed by the corresponding abbreviated virus names, as listed in Table S1. The scale bar represents one expected amino acid substitution per site.

### Genetic diversity and purifying selection among virus variants

The genomes of the three CgVv1 variants exhibited high sequence conservation and strict collinearity, with pairwise complete-genome nucleotide identities ranging from 96.3% to 97.0% and a complete absence of insertion-deletion events (indels) (**Table 3**). Amino acid identities ranged from 98.6% to 99.6% for the CP and 98.7% to 99.3% for the RdRp. Single-nucleotide polymorphisms (SNPs) displayed a pronounced transition bias, with transitions (Ts) occurring approximately five times more frequently than transversions (Tv): ratios of 4.41–5.16.

Genome-wide nucleotide diversity was uniformly low across the sequence (mean nucleotide diversity π = 0.034; **Fig. 3**). Among the 25 non-synonymous substitutions distinguishing the isolates, none altered the catalytic GDD triad, and Grantham distance scoring indicated predominantly conservative amino acid replacements (mean score = 62; 24/25 conservative or moderately conservative). Non-synonymous to synonymous substitution rate ratios were consistently low for both cistrons (ω = dN/dS = 0.012–0.072; NG86/LWL85), confirming strong purifying selection acting on structural and enzymatic proteins.

**Table 3.** Pairwise genomic and amino acid sequence comparisons among the three Colletotrichum graminicola victorivirus 1 (CgVv1) variants, designated according to the fungal isolate of origin.

| **Comparison** | **Genome nt identity (%)** | **SNPs** | **Ts** | **Tv** | **Ts/Tv** | **CP aa identity (%)** | **RdRp aa identity (%)** |
|---|---|---|---|---|---|---|---|
| BR-75900-1 vs BR-73000-1 | 96.99 | 154 | 129 | 25 | 5.16 | 99.62 | 99.27 |
| BR-75900-1 vs JAB2 | 96.30 | 189 | 158 | 31 | 5.10 | 98.59 | 98.79 |
| BR-73000-1 vs JAB2 | 96.61 | 173 | 141 | 32 | 4.41 | 98.72 | 98.67 |

nt, nucleotide; aa, amino acid; SNPs, single-nucleotide polymorphisms; Ts, transitions; Tv, transversions; CP, coat protein; RdRp, RNA-dependent RNA polymerase.

**Figure 3.**
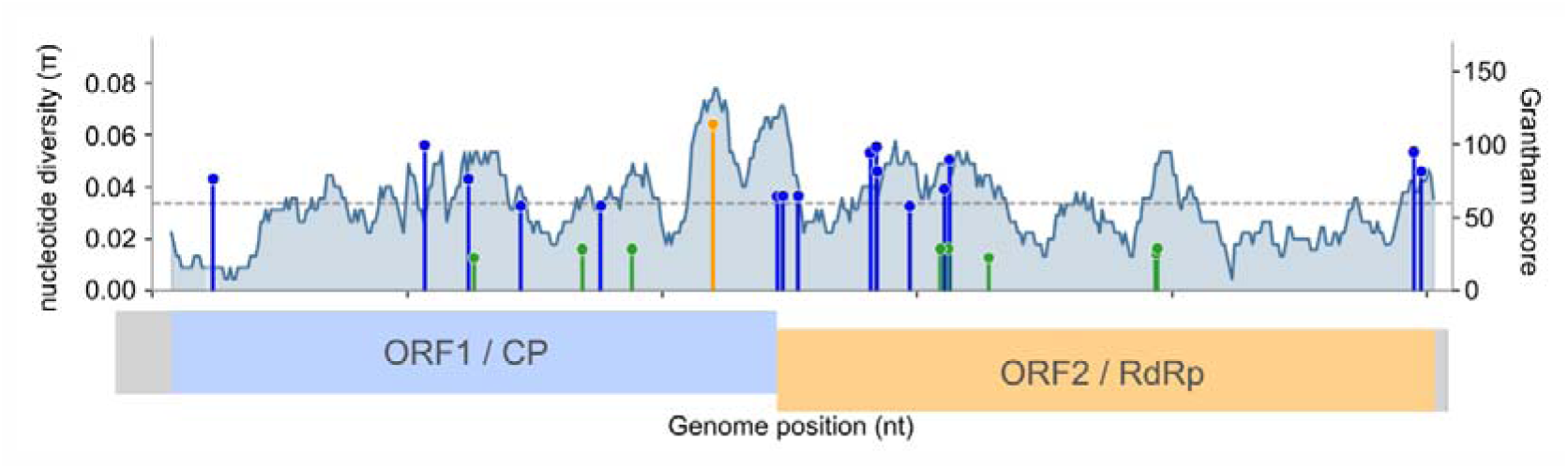
Genome-wide nucleotide diversity and non-synonymous substitution profile in Colletotrichum graminicola victorivirus 1. Upper panel: Sliding-window plot of nucleotide diversity (left y-axis; π) across the genome. The horizontal dashed line indicates the mean genome-wide nucleotide diversity (mean π = 0.034). Individual non-synonymous amino acid substitutions are plotted according to their genomic coordinates and Grantham scores (right y-axis), and classified as conservative (green; 0–50), moderately conservative (blue; 51–100), or moderately radical (orange; 101–150). Lower panel: Schematic representation of the genomic organization, showing ORF1 encoding the coat protein (CP) and ORF2 encoding the RNA-dependent RNA polymerase (RdRp). Genome coordinates are expressed in nucleotides (nt).

### Canonical simple hairpins are the predominant topology in the regions flanking the AUGA motif

**Figure 4.**
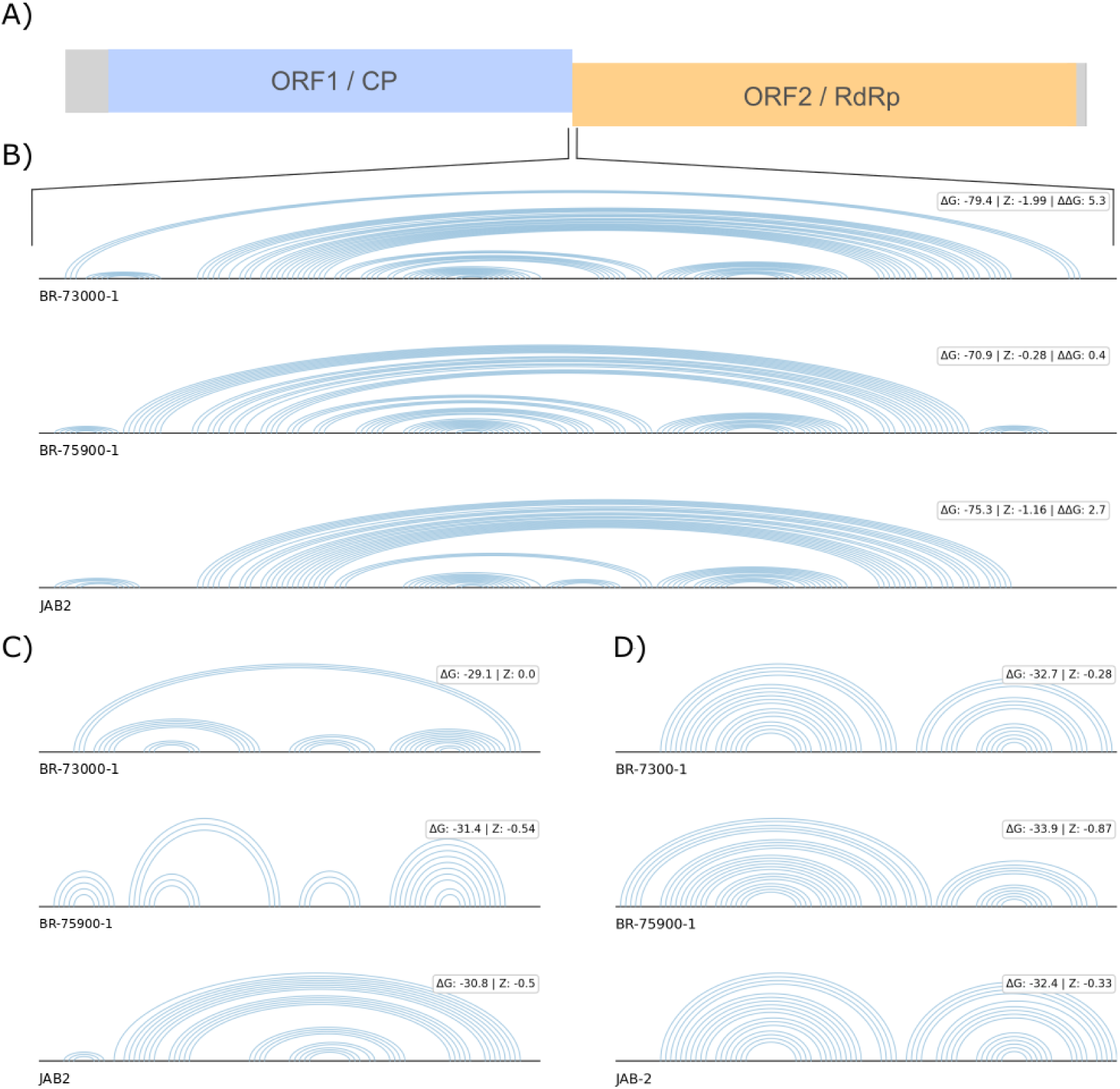
Predicted RNA secondary structure base-pairing patterns flanking the ORF1/ORF2 overlap in Colletotrichum graminicola victorivirus 1 (CgVv1) isolates. (A) Schematic representation of the CgVv1 genomic organization highlighting the overlapping open reading frames (ORF1/CP, blue; ORF2/RdRp, orange). (B) Arc diagrams of predicted minimum free energy (MFE) secondary structures across the full contiguous genomic window spanning the junction region in isolates BR-73000-1, BR-75900-1 and JAB2. (C) Compartmentalized arc diagrams displaying base-pairing patterns localized strictly within the 100-nt upstream region (−100 to −1 nt relative to the first base of the stop–restart motif). (D) Compartmentalized arc diagrams displaying base-pairing patterns localized strictly within the 100-nt downstream region (+4 to +103 nt relative to the motif). Arcs represent canonical MFE base pairs predicted independently using RNAstructure.

Topological analysis of both flanking regions revealed that canonical, knot-free simple hairpins represent the native MFE state across the vast majority of evaluated clade b *Victorivirus* (**Table S2; Fig. 4**). While rare exceptions were observed (such as localized pseudoknots in MoV2, GaRV-L1, PdV1, and NpVV2), predictions incorporating non-nested cross-links using the ProbKnot algorithm consistently failed to reduce the thermodynamic free energy of the RNA ensemble for most sequences. Instead, forced pseudoknot models generally incurred a consistent energetic penalty or remained thermodynamically neutral (ΔΔG ≥ 0.00 kcal/mol for most upstream and downstream regions; **Table S2**), thereby ruling out the necessity of stable H-type pseudoknots as a universal structural requirement for mediating translational reinitiation within this clade.

Thermodynamic significance analysis using dinucleotide-shuffled controls (Z-score) revealed distinct, spatially compartmentalized patterns of evolutionary selective pressure. In the 100-nt upstream window, highly significant structural stabilization (Z ≤ -2.0) was restricted to five specific isolates: MoV2 (Z = -4.20), FpVV1 (Z = -2.54), NoRV1 (Z = -2.46), MpVV2 (Z = -2.44), and AleTV1 (Z = -2.14). Notably, none of the three closely related CgVv1 isolates (BR-73000-1, BR-75900-1 and JAB2) exhibited statistically significant structural stabilization in their upstream windows (-0.54 ≤ Z ≤ 0.00), indicating a lack of purifying selective pressure maintaining the upstream stem-loop beyond basic nucleotide composition.

Conversely, the 100-nt downstream region exhibited statistically significant structural conservation (Z ≤ -2.0) in a distinct subset of isolates: UvRV3 (Z = -2.85), SsRV2 (Z = -2.49), and PdV1 (Z = -2.39). For the remaining isolates, including all three CgVv1 variants (-0.87 ≤ Z ≤ -0.28), folding free energies in both flanking regions did not deviate significantly from random dinucleotide-shuffled expectations. This indicates that their baseline structural stability is predominantly driven by nucleotide composition biases (such as regional GC content) rather than specific evolutionary selection for a conserved secondary structure.

### Codon usage and genome composition

Codon usage and genome composition of CgVv1 revealed a marked GC-rich profile (overall genomic GC of 61%, GC at the third codon position [GC3] of 70%) accompanied by a moderate effective number of codons (ENC = 52.1; Table S4). Although CgVv1 codon usage correlated strongly with that of its fungal host *C. graminicola* (RSCU r = 0.84; **Fig. 5A**), dinucleotide frequency analysis demonstrated a near-random distribution without CpG suppression (observed-to-expected ratio = 1.05). This pattern is consistent with dinucleotide distributions in fungal hosts, characterized by unbiased CpG frequencies and only mild TpA depletion (0.80). Neutrality plot analysis (GC12 vs. GC3; **Fig. 5B**) yielded a regression slope of −0.41. The absence of a positive relationship between GC12 and GC3 indicates that variation at the third codon position is largely uncoupled from variation at the first and second positions, a pattern not expected if mutational pressure acted uniformly across codon positions, and therefore implies a substantial contribution of selection to codon usage (ENC-plot and dinucleotide details in **Fig. S2**). Across members of the family *Pseudototiviridae*, correspondence analysis of RdRp codon usage confirmed that the primary axis of variation (46% of total variance) corresponds directly to GC3 bias (r = 0.98), with CgVv1 conforming to this macroevolutionary trend (**Fig. 5C**).

**Figure 5.**
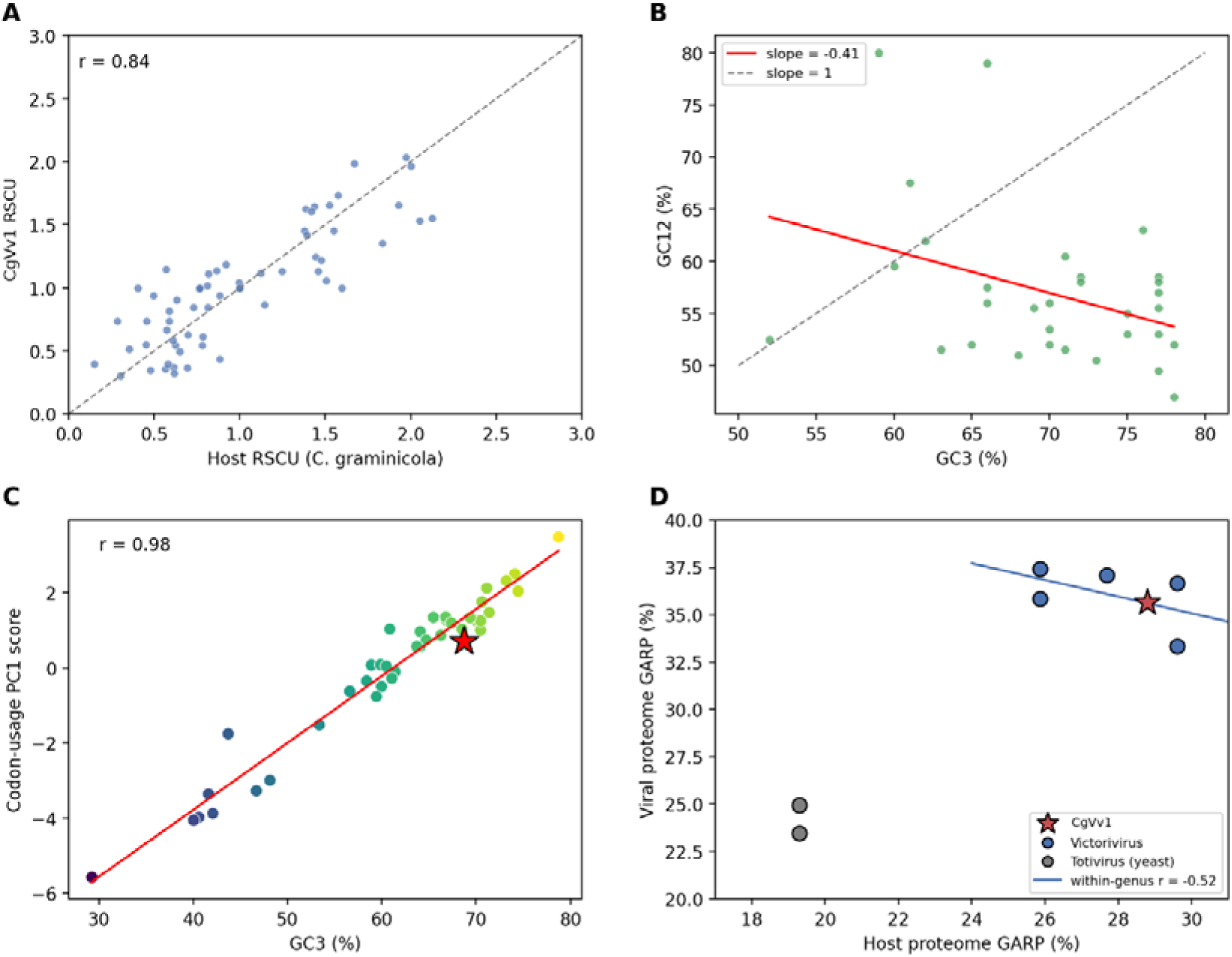
Codon usage and genome composition of CgVv1. (A) CgVv1 versus host (*C. graminicola*) RSCU (r = 0.84). (B) Neutrality plot (GC12 vs. GC3; regression slope −0.41). (C) Correspondence analysis of RdRp codon usage across members of the family *Pseudototiviridae*: PC1 versus GC3 (r = 0.98), with CgVv1 (star) following the trend. (D) Controlled test of host-composition tracking (GARP index): viral versus host proteome GARP for victoriviruses (blue; CgVv1, star) and *Saccharomyces* totiviruses (grey). Within the genus *Victorivirus*, no positive association with host composition is apparent (r = −0.52; viral GARP ∼33–37% regardless of host), indicating a conserved viral-lineage property rather than host adaptation.

Although the genomic composition of CgVv1 mirrors that of its host, three independent lines of evidence demonstrate that this resemblance stems from shared GC-richness rather than host-specific translational adaptation. First, translational efficiency metrics indicate that CgVv1 is translationally deoptimized within the host environment: its tRNA adaptation index (tAI) resides in the 24th percentile of host coding sequences, while its codon-pair bias (CPB) falls to the 1st percentile (**Fig. S3**), despite aligning with host base composition. Second, the degree of codon usage matching between CgVv1 and fungal genomes strictly tracks overall fungal GC content across a five-species panel (r = 0.96), exhibiting highest similarity with GC-rich fungi and negative correlation with AT-rich yeast (*Saccharomyces cerevisiae*), confirming that the match is driven by base composition rather than Colletotrichum-specific co-adaptation (**Fig. S3**). Third, a controlled comparison of amino acid composition (GARP index: Gly, Ala, Arg, Pro) across a broader panel of victoriviruses and their respective hosts revealed no positive association between viral and host proteomic GC content (r = -0.52; **Fig. 5D**). Victoriviruses maintain a uniformly high GARP content (33-37%) regardless of host GC composition, including isolates infecting lower-GC hosts such as *Sclerotinia* species. The reduced GARP index observed in *Saccharomyces* spp. totiviruses reflects a genus-level divergence confounded by host GC content. We therefore conclude that the GC-rich codon and amino acid composition of CgVv1 (enriched in GC-encoded residues Ala/Pro/Gly/Arg and depleted in AT-encoded residues Lys/Ile; **Fig. S3**) represents an ancestrally conserved lineage property tracking the virus’s own genomic GC content, rather than an active translational adaptation; the compositional match to *C. graminicola* represents a co-occurrence of two independently GC-rich entities.

### Structural characterization of the coat protein and RNA-dependent RNA polymerase

AlphaFold2 structural modeling yielded high-confidence three-dimensional predictions for both the CP (781 aa) and the RdRp (827 aa) of CgVv1 (Table 4;**Fig. 6**A). The RdRp model exhibited high predicted local confidence throughout its catalytic core (aa 114–575; mean per-residue predicted Local Distance Difference Test [pLDDT] = 96.0; overall mean pLDDT = 95.5), including the conserved catalytic GDD motif (**Fig. 6**D). For the coat protein, the folded N-terminal core domain (aa 1–640; Pfam: pfam05518) folded with high confidence (mean pLDDT = 91.0), whereas its C-terminal extension (aa 641–781) displayed a pronounced drop in confidence scores (mean pLDDT = 47.0; Fig. 6B). This localized reduction in pLDDT aligns directly with the proline/glycine-rich intrinsically disordered region (P/G-rich IDR) identified at the C-terminus of ORF1 (**Fig. 1B**) and independently predicted by metapredict disorder profiling. Predicted structural models across the three CgVv1 variants (BR-75900-1, BR-73000-1, and JAB2) were highly congruent, with C-alpha root-mean-square deviations (RMSD) ranging from 0.34 to 0.61 Å for the RdRp and 1.1 to 1.4 Å for the CP core body. Foldseek structural searches against the Protein Data Bank (PDB) and the AlphaFold Database (Table S3) identified the capsid protein of Leishmania RNA virus 1 (LRV1; PDB: 7NS2; TM-score = 0.85) as the closest structural match to the CgVv1 CP, followed by more distant structural similarity to Totivirus L-A/L-BC and Trichomonas vaginalis virus capsids (**Fig. 6C**).

**Figure 6.**
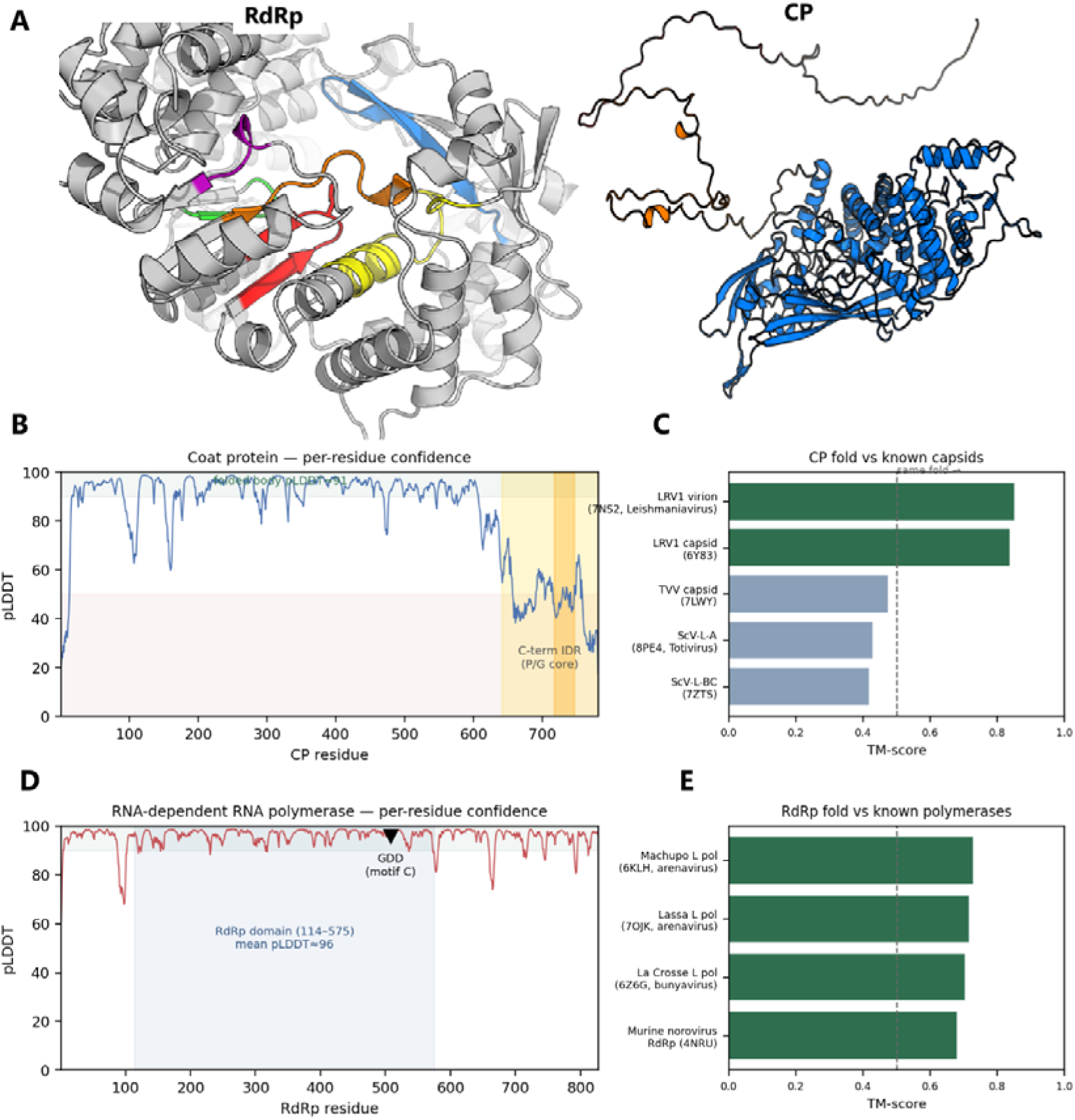
Structural modeling, per-residue confidence, and fold-homology analysis of CgVv1 RdRp and coat protein (CP). (A) Three-dimensional cartoon representations of the predicted AlphaFold2 models. Left: RdRp tertiary structure with the six canonical catalytic motifs (F, A, B, C, D, E) highlighted in distinct colors and converging around the catalytic pocket. Right: CP monomer colored by structural regions, depicting the N-terminal folded body (aa 1–640) and the C-terminal extension (aa 641–781). (B) Per-residue pLDDT confidence profile along the CP cistron. The structured core domain displays high model confidence (mean pLDDT ≈ 91.0), whereas the C-terminal proline/glycine-rich region undergoes a marked drop in pLDDT (mean ≈ 47.0), consistent with an intrinsically disordered region (IDR). (C) Structural alignment scores (TM-score) of the CgVv1 CP against representative totivirid capsid proteins, showing highest structural similarity to the Leishmania RNA virus 1 (LRV1) virion subunit (PDB: 7NS2; TM-score ≈ 0.85). (D) Per-residue pLDDT confidence profile across the RdRp sequence, showing uniformly high confidence across the catalytic core domain (aa 114–575; mean pLDDT ≈ 96.0) and highlighting the catalytic GDD triad in motif C. (E) Structural homology benchmarking (TM-score) of the CgVv1 RdRp fold against representative viral polymerases, indicating structural correspondence with arenavirus, bunyavirus, and calicivirus polymerase cores.

Given the high structural correspondence between the CgVv1 CP subunit and that of LRV1 (TM-score = 0.85; **Fig. 6C**), a candidate T=2 icosahedral virion model was constructed using the LRV1 capsid lattice as a structural template. Applying icosahedral symmetry operators to the two-subunit asymmetric unit yields a closed, single-shelled, hollow icosahedral particle model with an estimated outer diameter of ∼426 Å (**Fig. 7A,B**). In this predicted arrangement, 120 CP subunits assemble as 60 homodimers, mirroring the architectural hallmark of the family *Pseudototiviridae*. A template-matched homodimer, rather than the unconstrained AlphaFold-predicted dimer (which positioned subunits at an unphysical distance of ∼100 Å), was utilized as the asymmetric unit to represent a plausible biological assembly.

Electrostatic potential calculations along the interior, RNA-facing lining of the predicted capsid shell revealed an absence of a net positive charge. The calculated electrostatic charge distribution along the inner surface did not deviate significantly from randomized residue permutations (permutation p = 0.40; charge-to-radius correlation ≈ 0; Fig. S4). This observation indicates that CgVv1 lacks a highly basic interior surface, a feature consistent with electrostatic profiles reported for double-stranded RNA totivirids.

The RdRp adopts the canonical right-hand viral polymerase fold, superimposing onto the catalytic core domains of calicivirus RdRps and segmented negative-sense RNA virus L-polymerases (TM-score = 0.68–0.73; **Fig. 6E**). Extending the search to the AlphaFold Database additionally retrieved cellular reverse transcriptases, including those associated with bacterial retrons, group II introns and telomerase, among the closest structural matches to the CgVv1 RdRp core (Table S3). All six canonical polymerase motifs (F, A, B, C, D, and E) cluster within 18 Å of the invariant catalytic GDD motif (aa 508; Fig. 6D) in three-dimensional space with high local confidence (pLDDT = 92.0–96.0; **Fig. 6A,D**).

**Figure 7.**
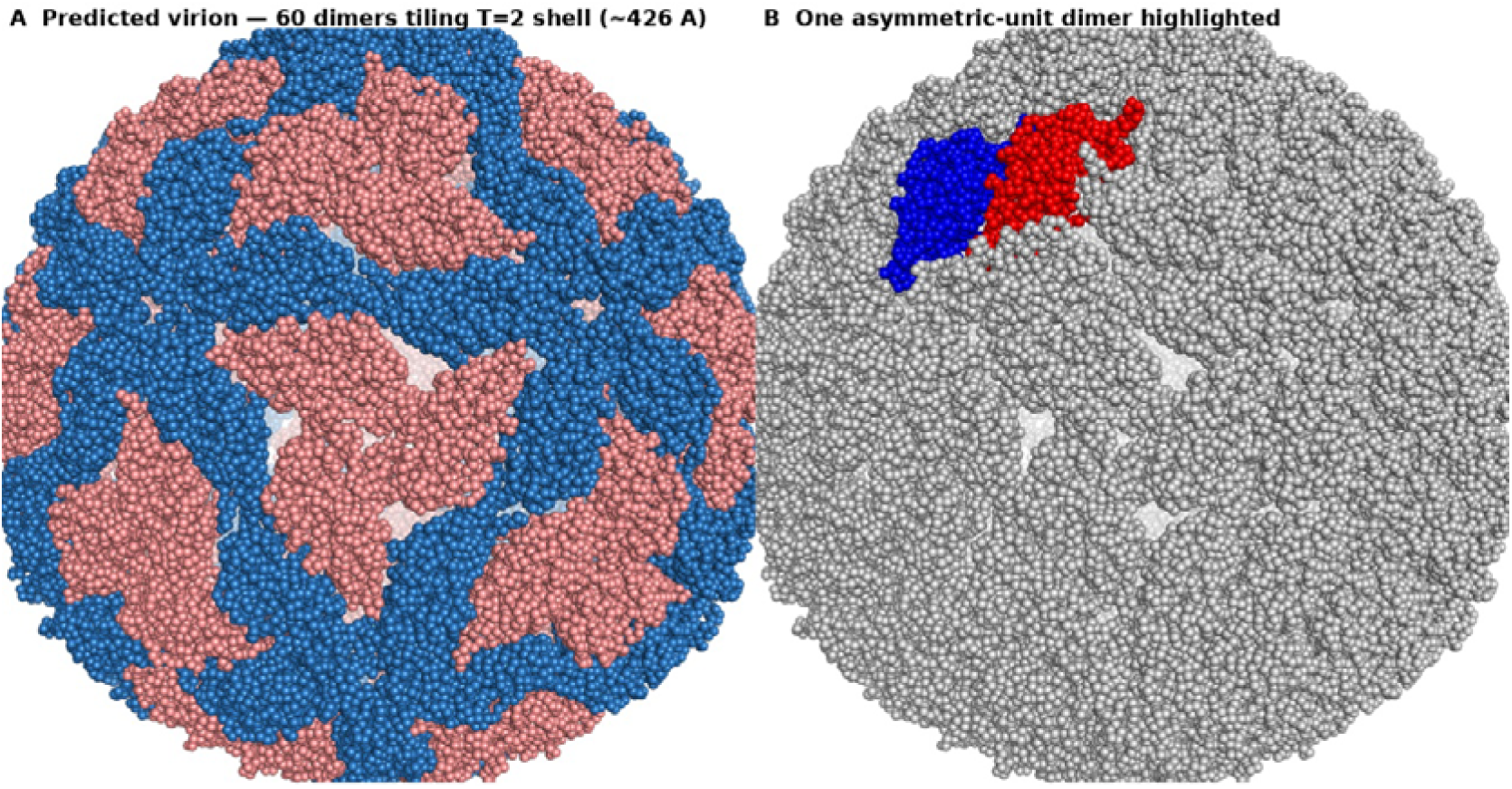
Homology-based T=2 virion model of CgVv1. Structural model of the CgVv1 capsid constructed using the LRV1 T=2 icosahedral lattice as a template. (A) Surface representation of the full virion model colored by subunit pairs, illustrating the 60 homodimers that tile the icosahedral shell. (B) Cutaway view of the capsid shell with a single asymmetric-unit homodimer highlighted in color against the gray background. The predicted particle forms a closed, single-shelled icosahedral assembly of ∼426 Å in diameter composed of 120 CP subunits.

**Table 4.** Summary of the predicted structural characteristics of the *Colletotrichum graminicola* victorivirus 1 (CgVv1) coat protein, RNA-dependent RNA polymerase and virion.

| **Property** | **Result** |
|---|---|
| RdRp model confidence (mean pLDDT) | 95.5 overall; 96.0 across the catalytic core (aa 114–575) |
| CP folded body, aa 1–640 (mean pLDDT) | 91.0 |
| CP C-terminal extension, aa 641–781 | Intrinsically disordered (mean pLDDT 47.0) |
| Inter-isolate Cα RMSD (RdRp / CP body) | 0.34–0.61 Å / 1.1–1.4 Å |
| Closest CP structural homolog (PDB) | LRV1 virion subunit (7NS2); TM-score 0.85 |
| Closest RdRp structural homologs (PDB) | Arenavirus and bunyavirus L-polymerase and calicivirus RdRp cores; TM-score 0.68–0.73 |
| CP matches in the AlphaFold Database | Viral capsid proteins only; no cellular homolog retrieved |
| RdRp matches in the AlphaFold Database | Viral RdRps and cellular reverse transcriptases |
| Predicted virion architecture | T=2; 120 CP subunits (60 homodimers); ~426 Å outer diameter |
| Capsid interior electrostatics | Not basic (permutation p = 0.40) |

## Discussion

Mycoviruses have been identified in a variety of pathogens of the genus *Colletotrichum*. We report here the identification of a novel victorivirus, Colletotrichum graminicola victorivirus 1 (CgVv1), in three isolates of *C. graminicola*. We provide an integrated characterization of CgVv1 encompassing genome organization, phylogenetic placement, predicted protein structures, a candidate capsid architecture, a putative cis-acting RNA element involved in translational termination–reinitiation, and genome compositional patterns. To our knowledge, this is the first mycovirus identified in *C. graminicola*, which expands the set of *Colletotrichum* species known to host mycoviruses. Furthermore, because CgVv1 belongs to the genus *Victorivirus*, its identification adds *C. graminicola* to the list of *Colletotrichum* species known to harbor members of this viral genus. The present study provides a genomic and evolutionary foundation for subsequent investigations into the biology of this virus–fungus association.

The three virus sequences obtained from isolates BR-75900-1, BR-73000-1, and JAB2 exhibit 96.3–97.0% nucleotide identity across their genomes, with no detected insertion–deletion events, supporting their interpretation as closely related variants of a single viral lineage. In contrast, the predicted RdRp of CgVv1 shares at most 57.85% amino acid identity with the reference sequences included in the comparative analysis. This substantial divergence supports its distinction from previously characterized victoriviruses. Importantly, the original ICTV framework for the genus *Victorivirus* described a maximum 70% amino acid identity between recognized species in pairwise comparisons of RdRp. This ICTV adopted genus-specific criterion is distinct from the 90% identity threshold proposed for clustering RdRp palmprint sequences into species-like operational taxonomic units (**Babaian & Edgar, 2022; Edgar et al., 2022**). Because these approaches involve different taxonomic frameworks and potentially different sequence regions, their thresholds should not be treated as interchangeable. Nevertheless, the observed sequence divergence, together with the phylogenetic and genomic evidence, supports the recognition of CgVv1 as a distinct species-level viral lineage. Its formal taxonomic placement should be considered in the context of the current ICTV classification, which places *Victorivirus* within the family *Pseudototiviridae*.

The ML phylogeny places CgVv1 within the sampled diversity of *Victorivirus*, with maximal statistical support for its placement. At a broader taxonomic scale, however, the inferred topology recovers *Victorivirus* as non-monophyletic, with *Leishmaniavirus* nested relative to two distinct victorivirus subclades. This result raises the possibility that the evolutionary relationships among these genera warrant further investigation, but it should be interpreted cautiously in light of the substitution saturation detected in deep interclade comparisons. Substitution saturation progressively erodes historical signal and can compromise the accuracy of inferred phylogenetic relationships, even when statistical support is high (**Duchêne et al., 2022**). In contrast, the absence of detected saturation in the intraclade comparisons encompassing Clade III, which includes *Victorivirus*, *Leishmaniavirus*, and *Eimeriavirus* in the present analysis, indicates that these comparisons retain greater potential for phylogenetic inference. Accordingly, the placement of CgVv1 within the sampled victorivirus lineage is better supported than the deeper relationships among the major clades. The apparent non-monophyly of *Victorivirus* should therefore be regarded as a hypothesis emerging from the current reconstruction rather than a definitive basis for taxonomic revision. Broader taxon sampling and additional phylogenetic evidence will be needed to determine whether this topology reflects the evolutionary history of these lineages or limitations associated with deep sequence divergence.

AlphaFold2-based structural predictions and Foldseek comparisons provide complementary insights into the protein architecture of CgVv1. AlphaFold2 has substantially expanded the ability to predict protein structures from amino acid sequences, while structure-based search methods facilitate the detection of remote structural similarities that may be difficult to identify using sequence comparisons alone (**Jumper et al., 2021; van Kempen et al., 2024**). The CgVv1 CP displays high structural similarity to the capsid protein of *Leishmania* RNA virus 1 (LRV1), with a TM-score of 0.85. This result supports the inference that the two proteins share a similar overall fold despite their sequence divergence. The experimentally determined LRV1 capsid structure comprises 120 CP copies organized into asymmetric dimers within an icosahedral shell (**Procházková et al., 2021**). In this context, the structural correspondence provides a rationale for proposing a candidate 120-subunit capsid lattice for CgVv1. Nevertheless, the predicted assembly remains a structural hypothesis: similarity between individual CP folds does not establish that the proteins adopt identical quaternary arrangements or that CgVv1 forms particles with precisely the proposed architecture. Direct structural or particle-level evidence will be required to validate the predicted assembly.

The predicted CgVv1 RdRp exhibits the canonical right-handed polymerase fold, comprising fingers, palm, and thumb subdomains, with the conserved catalytic motifs arranged around the active site. The GDD sequence at amino acid position 508 is consistent with the conserved catalytic architecture characteristic of many viral RdRps (**Venkataraman et al., 2018**). Structure-based comparisons also revealed similarities between the CgVv1 RdRp catalytic core and cellular reverse transcriptases, including those associated with bacterial retrons, group II introns, and telomerase. These correspondences are consistent with the broader structural conservation observed among template-dependent nucleic acid polymerases, despite substantial divergence in their primary sequences (**Babaian & Edgar, 2022; Venkataraman et al., 2018**). However, structural resemblance alone does not establish a direct evolutionary relationship between CgVv1 RdRp and any of these cellular enzymes. The principal contribution of these comparisons is therefore to identify conserved architectural features that may inform future investigations of polymerase function and evolution.

A particularly informative feature of the CgVv1 genome is the overlapping AUGA tetranucleotide at the junction of the CP and RdRp ORFs. In characterized victoriviruses, the downstream RdRp ORF is expressed through coupled termination–reinitiation, also referred to as stop–restart translation, rather than through the ribosomal frameshifting mechanism used by some other totiviruses. Experimental work on *Helminthosporium victoriae* virus 190S (HvV190S) has shown that the AUGA motif and the surrounding upstream RNA sequence are important for this process, with a predicted pseudoknot implicated in translational activity (**Li et al., 2011, 2015**). These observations provide a mechanistic framework for interpreting the corresponding region in CgVv1.

The MFE predictions obtained for the genomic regions flanking the AUGA motif identified simple hairpins as the predominant optimal folding topology across the evaluated clade b victoriviruses. Furthermore, constrained folding predictions incorporating pseudoknot cross-links did not yield a thermodynamic advantage over the alternative folds evaluated, as indicated by ΔΔG values greater than or equal to zero. These results suggest that the proposed H-type pseudoknot was not energetically favored under the particular modeling conditions used. However, they do not demonstrate that pseudoknots are biologically unnecessary for translational termination–reinitiation. In vitro experiments with HvV190S showed that disrupting the predicted pseudoknot impaired stop–restart activity, whereas compensatory substitutions restoring the pairing also restored activity (**Li et al., 2015**). The apparent discrepancy between the experimental observations in HvV190S and the predictions obtained for CgVv1 may reflect differences in sequence context, the structural constraints imposed during modeling, or limitations in representing alternative RNA conformations. More generally, RNA secondary structures can contribute to viral gene expression and replication, but their functional interpretation requires more than MFE predictions alone (**Andrews et al., 2020**). The interpretation of predicted RNA structures must account for the possibility that functional RNA elements populate multiple conformational states rather than a single, thermodynamically preferred fold. Studies of viral programmed −1 ribosomal frameshifting have shown that frameshifting efficiency can correlate with RNA conformational plasticity, defined as the propensity to populate alternative or partially folded conformations, rather than simply with resistance to mechanical unfolding (**Ritchie et al., 2012; Halma et al., 2019; Chang & Wen, 2021**). Although −1 frameshifting and the termination–reinitiation mechanism employed by victoriviruses are distinct translational strategies, these findings highlight a general limitation of interpreting RNA function exclusively from MFE structures. Accordingly, the predominant hairpin topologies and the absence of a predicted thermodynamic advantage for the H-type pseudoknot in the CgVv1 AUGA-flanking region do not exclude the possibility that alternative conformations contribute to translational regulation. Whether such conformational heterogeneity influences downstream RdRp expression in CgVv1 remains to be established experimentally.

Thermodynamic comparisons against dinucleotide-shuffled controls indicate that unusual structural stabilization in the regions flanking the AUGA motif is restricted to a minority of clade b victoriviruses. None of the three CgVv1 variants deviated appreciably from its own null distribution in either window (upstream, −0.54 ≤ Z ≤ 0.00; downstream, −0.87 ≤ Z ≤ −0.28), whereas Z-scores below −2.0 were recovered upstream in MoV2, FpVV1, NoRV1, MpVV2 and AleTV1, and downstream in UvRV3, SsRV2 and PdV1. For CgVv1, therefore, the predicted stability of both flanking regions is consistent with what its nucleotide and dinucleotide composition alone would generate, and provides no evidence of selection maintaining a particular fold. This negative result should nonetheless be interpreted with care. A Z-score computed against dinucleotide-shuffled controls tests only whether a sequence folds more stably than compositionally matched randomizations; a functional RNA element need not be unusually stable in that sense, particularly when it is short or when its activity depends on a conformational transition rather than on thermodynamic stability. The stabilization detected in other clade b members should likewise be regarded as preliminary, since unusually stable predicted folding does not by itself demonstrate purifying selection acting on an RNA structure. Experimental approaches, including RNA structure probing and functional reporter assays combined with targeted mutagenesis, would be needed to establish whether these differences affect translational reinitiation or other aspects of viral gene expression.

The comparative analysis of the three CgVv1 variants also indicates substantial conservation of protein-coding regions. Both the CP and RdRp cistrons yielded low nonsynonymous-to-synonymous substitution rate ratios (ω = 0.012–0.072), consistent with strong purifying selection against amino acid changes. The absence of detected insertion–deletion events and the mean Grantham distance of 62 are compatible with the maintenance of protein sequence and physicochemical properties during diversification of the sampled variants. In addition, the transition/transversion ratios of 4.41–5.16 indicate a pronounced transition bias, while the nucleotide diversity estimate (π = 0.034) is consistent with limited divergence among the three sequences. Taken together, these observations suggest that the CgVv1 coding regions are evolutionarily constrained despite detectable nucleotide variation. However, because these estimates are based on only three closely related variants, their precision may be limited by the number and distribution of available substitutions, particularly synonymous changes. The estimated ω values should therefore be interpreted as evidence consistent with purifying selection rather than as definitive estimates of the long-term selective regime across the broader viral population.

The genome of CgVv1 is characterized by high GC content (61% overall and 70% at the third codon position, GC3), together with a strong correlation between its RSCU profile and that of *C. graminicola* (r = 0.84). Dinucleotide analysis revealed an observed-to-expected CpG ratio of 1.05 and a moderate depletion of TpA (0.80), indicating that the genome does not exhibit marked CpG underrepresentation under the metric applied. These compositional characteristics provide a useful starting point for examining the evolutionary processes shaping the viral genome, but they do not by themselves identify the mechanisms responsible for the observed patterns.

Three complementary observations argue against interpreting the similarity between the codon usage of CgVv1 and that of its host as evidence of strong host-specific translational adaptation. First, the predicted translational adaptation indices indicate relatively weak matching to the host translation-related metrics, with CgVv1 falling at the 24th percentile for the host tRNA adaptation index (tAI) and the 1st percentile for codon-pair bias (CPB). Second, in the five-species fungal comparison, viral codon usage similarity tracked host genomic GC content strongly (r = 0.96), suggesting that shared nucleotide composition may account for much of the apparent resemblance. Third, the GARP index, representing the combined frequency of glycine, alanine, arginine, and proline, remained relatively high across the compared victoriviruses (33–37%) and showed no positive correlation with host proteomic GC content in the analyzed dataset (r = −0.52). These results collectively favor a compositional explanation over a simple model of host-specific translational adaptation. However, the five-species comparison is limited in scale, and the relationships among codon usage, host composition, and translation-related metrics are not necessarily independent.

More generally, viral codon usage reflects the combined effects of mutation and multiple forms of selection rather than a simple tendency to match host codon preferences (**Mordstein et al., 2021**). The strong correlation between the codon usage of CgVv1 and its host should therefore be interpreted in the context of their shared GC richness, particularly given the weak matching observed for the tAI and CPB metrics. The neutrality plot provides an additional means of examining the relative influence of compositional and selective constraints, but its quantitative interpretation requires care. The negative regression slope obtained for CgVv1 (−0.41) indicates that GC12 and GC3 are not positively coupled and therefore cannot be translated into a simple percentage contribution of mutational pressure under the conventional neutrality-plot framework (Sueoka, 1988). Accordingly, the present results support a multifactorial interpretation of genome composition but do not, in their current form, establish precise proportional contributions of mutation and selection. Nor do the comparisons prove that the GC-rich profile is exclusively an ancestral property of the victorivirus lineage. Rather, the combination of high viral GC content, limited correspondence with translation-related indices, and the observed patterns across the comparative dataset is consistent with lineage-associated compositional constraints that are not reducible to host-specific translational adaptation.

Taken together, the identification of CgVv1 extends the known diversity of victoriviruses associated with *Colletotrichum* and establishes a basis for examining the evolution of this viral lineage in *C. graminicola*. The integration of comparative genomics, phylogenetic analysis, protein structure prediction, and RNA folding calculations provides complementary hypotheses concerning viral taxonomy, protein architecture, gene expression, and genome composition. The strength of the conclusions nevertheless varies among these areas: sequence divergence and conservation are directly supported by comparative genomic data, whereas capsid assembly, RNA structural function, and the mechanistic basis of codon usage remain dependent on computational inference. In addition, the present study does not establish whether CgVv1 alters fungal growth, pathogenicity, or virulence. Future work combining experimental structural validation, functional assessment of the AUGA-associated RNA region, and phenotypic characterization of isogenic virus-infected and virus-free fungal isolates will be necessary to determine how CgVv1 interacts with its host. Such investigations will help clarify whether the genomic and structural features described here are associated with specific biological effects and will place this newly identified virus within a broader understanding of victorivirus diversity and evolution.

### Limitations

Several key conclusions in this study represent computationally derived predictions that require future experimental validation. Specifically, the predicted three-dimensional models of the coat protein and RdRp, the homology-based T=2 virion reconstruction, and the candidate cis-acting RNA structures warrant direct testing via functional assays, structural probing, or site-directed mutagenesis. Inferences regarding intra-species sequence conservation and purifying selection are based on three virus variants obtained from a single host species, which naturally constrains broader population-level evolutionary inference. In addition, raw-read mining across public Sequence Read Archive (SRA) datasets could reveal broader geographic or host distributions of this virus. The host compositional comparison is also constrained by the relatively narrow range of genomic GC contents represented among cultured victoriviruses and their fungal hosts, although the within-genus GARP index analysis remains robust.

### Significance

By integrating sequence alignment, structural modeling, RNA thermodynamic profiling, and controlled compositional analyses, this study advances the characterization of a novel mycovirus from a routine primary sequence report to an integrative evolutionary and structural profile. This work identifies the first mycovirus reported in *C. graminicola*, provides sequence-independent structural support for the conserved pseudototivirid capsid fold, illustrates structural correspondence between viral RdRps and cellular reverse transcriptases within a single fungal virus, and characterizes the RNA structural context of the AUGA termination–reinitiation signal. Moreover, by applying explicit controls, this study provides evidence that the GC-rich genome composition of victoriviruses reflects a conserved lineage property rather than host-driven translational adaptation. The multidisciplinary framework established here—combining confidence-aware structural modeling, coding-aware RNA structure analyses, and control-based composition metrics—offers a methodology applicable to the extensive diversity of mycoviruses currently known solely from sequence data.

## Author contributions

Conceptualization, A.G.J., H.D and M.D.G.-P.; sampling and fungal isolates and virus confirmation work S.G.-S., A.I.L.-S., S.G.-S. and M.D.G.-P. data analysis, A.G.J. and H.D; writing, original draft preparation, H.D.; writing, review and editing, A.G.J., M.D.G.-P. and H.D. All authors have read and agreed to the published version of the manuscript.

## Declaration of AI-assisted technologies

During the preparation of this work, the authors used Claude Opus 5.5 (Anthropic) to assist with analysis of public sequence data, figure preparation, and editing of the text. The authors reviewed and edited the output as needed and take full responsibility for the content of the published article.

## Supplementary figures

**Figure S1.**
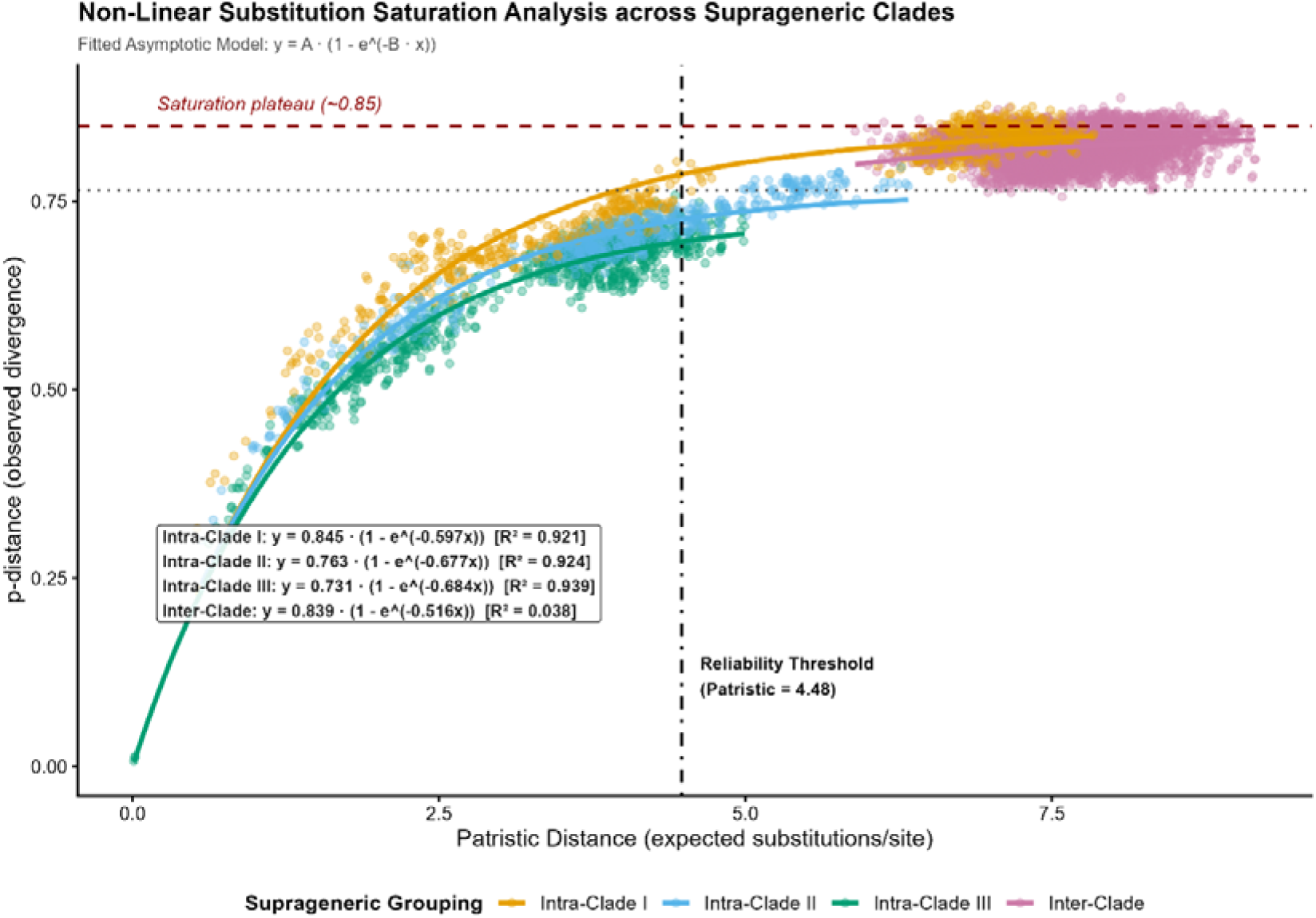
Substitution saturation analysis across suprageneric clades in suborder *Alphatotivirineae*. Observed pairwise amino acid divergence (p-distance) is plotted against expected evolutionary distance (patristic distance in substitutions per site) derived from the maximum-likelihood RdRp tree. Pairwise comparisons (N = 8,256) are categorized into suprageneric groupings: Intra-Clade I (Botybirnavirus, Phlegivirus, Megabirnavirus, Spicivirus, Fusagravirus), Intra-Clade II (Totivirus, Quadrivirus), Intra-Clade III (Leishmaniavirus, Eimeriavirus, Victorivirus), and Inter-Clade comparisons. Solid trend lines represent asymptotic non-linear regressions (y = A × (1 − e^(−Bx))) fitted to each group. The dashed red horizontal line indicates the empirical saturation plateau (∼0.85 p-distance), while the dotted gray horizontal line marks the 90% saturation threshold (p = 0.765). The dot-dashed vertical line indicates the reliability threshold for patristic distance (4.48).

**Figure S2.**
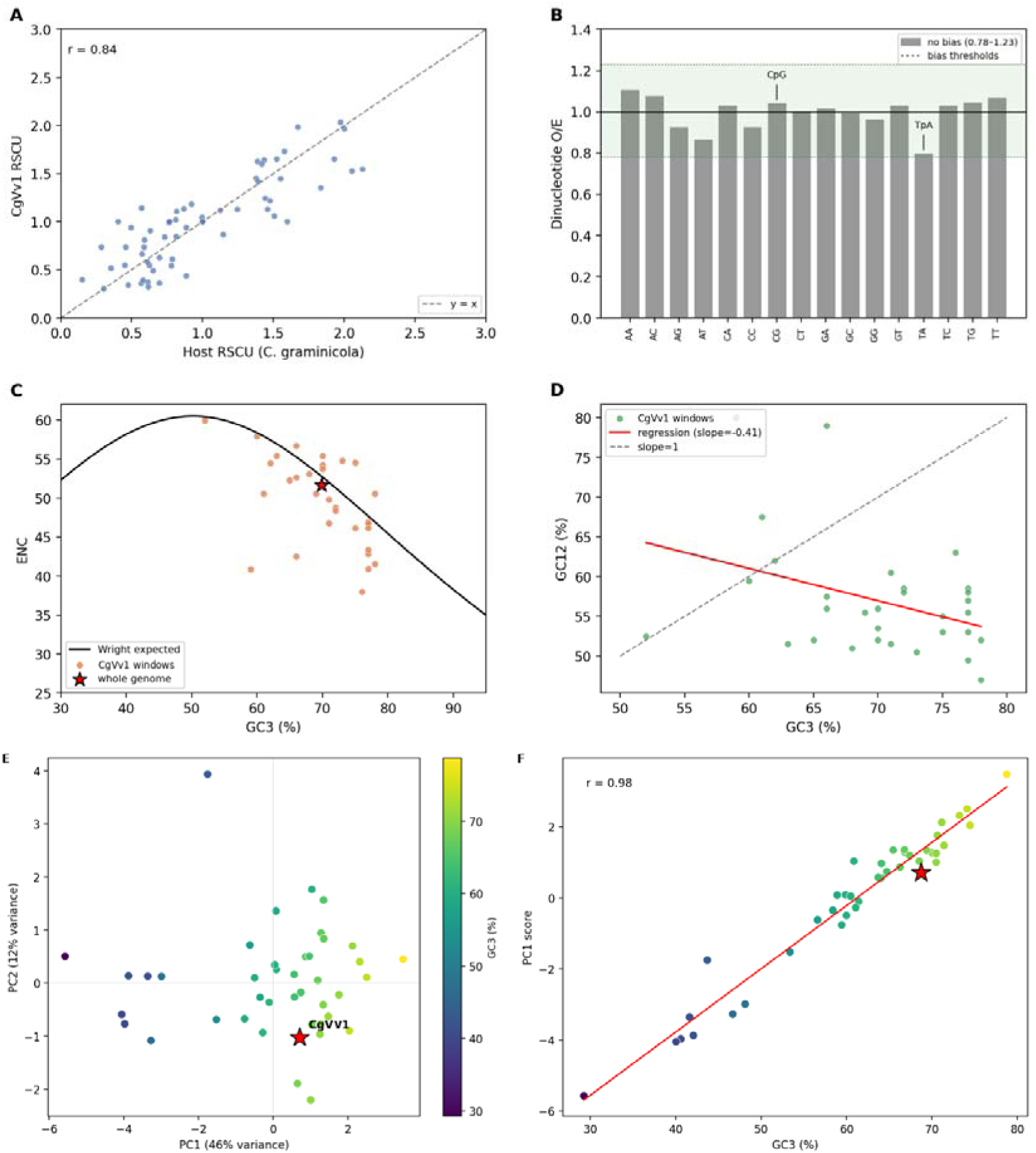
Codon usage and dinucleotide bias (detail). (A) CgVv1 versus host RSCU (r = 0.84). (B) Dinucleotide odds ratios (observed/expected); no dinucleotide is strongly biased and CpG is not suppressed (O/E 1.05). (C) ENC-plot (windows and whole genome) against Wright’s expectation. (D) Neutrality plot (GC12 vs GC3; slope −0.41). (E) Correspondence analysis of codon usage (PC1 vs PC2), with CgVv1 marked by the star. (F) PC1 score against GC3 (r = 0.98).

**Figure S3.**
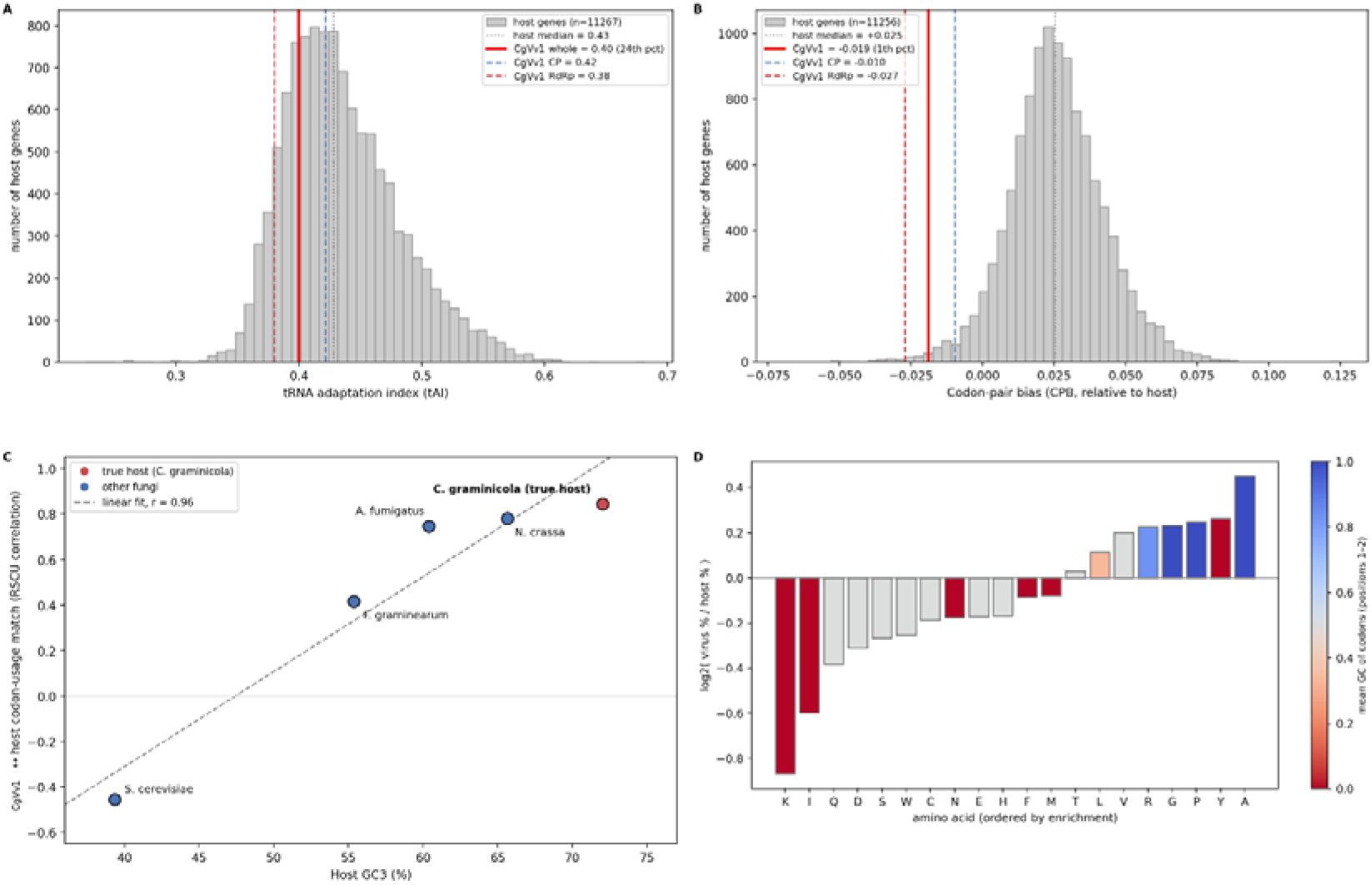
Codon-usage adaptation and composition (detail). (A) tRNA adaptation index (tAI) of CgVv1 relative to host genes (24th percentile). (B) Codon-pair bias relative to host genes (1st percentile). (C) CgVv1↔host codon-usage match versus host GC3 across five fungi (r = 0.96). (D) Amino-acid composition of the viral proteins relative to the host proteome, coloured by codon GC content. Together these show composition-matched but translationally deoptimized, GC-driven usage.

**Figure S4.**
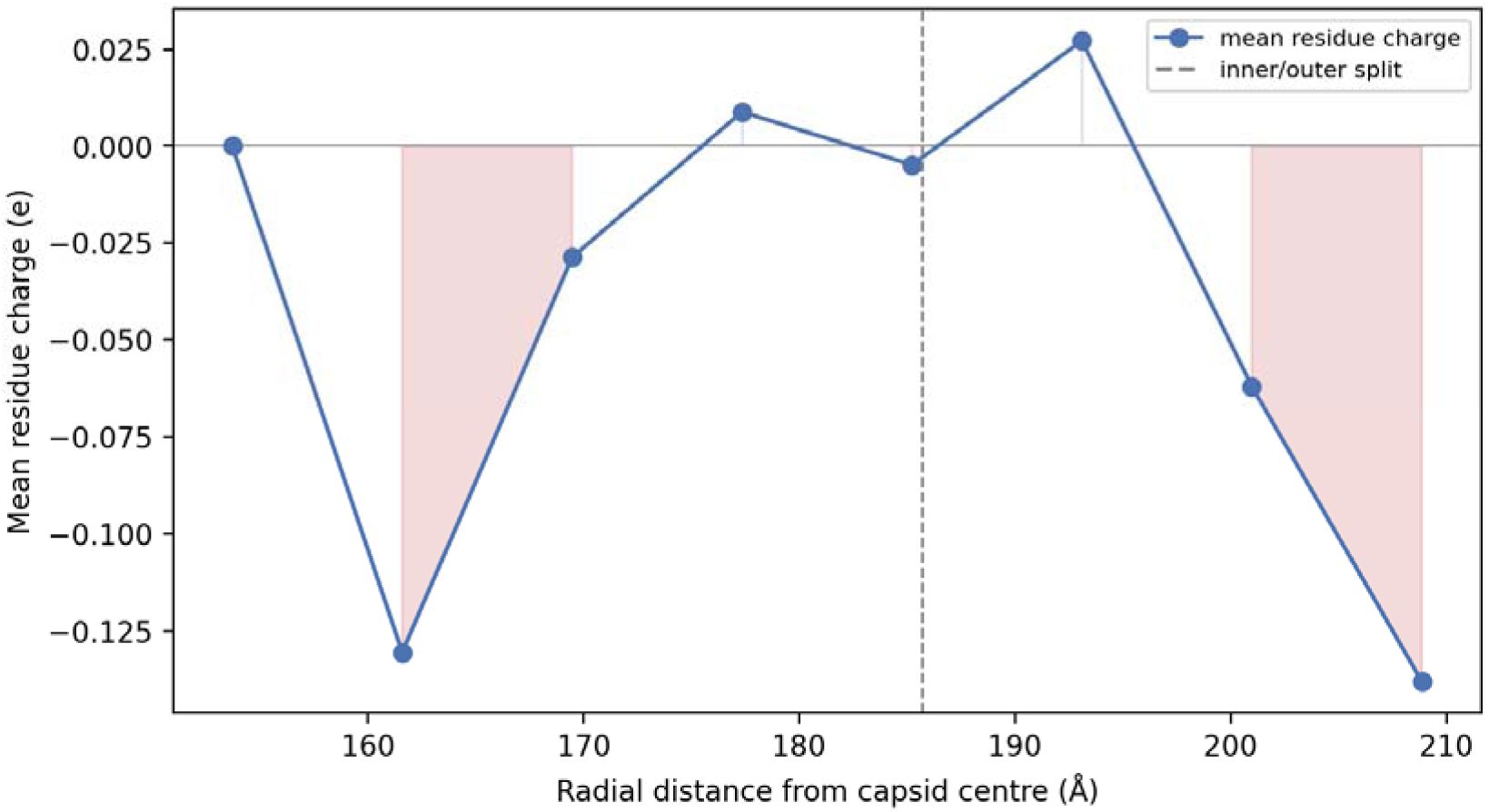
Capsid interior electrostatics. Radial mean-residue-charge profile of the CgVv1 capsid homology model from the shell centre outward. The RNA-facing inner lining is not basic (net negative; permutation p = 0.40).

